# Fratricide-resistant CD99-directed CAR T cells for diffuse midline glioma and H3-wildtype pontine high-grade glioma

**DOI:** 10.64898/2026.12.14.774046

**Authors:** Ilango Balakrishnan, Krishna Madhavan, Lillie Leach, Dianzheng Zhao, Senthilnath Lakshmanachetty, Breauna Brunt, Angela Pierce, Joshua Obrecht, Charles Cuttino, Joshua Michlin, Hannah Chatwin, Devika Bose, Bridget Sanford, Tzu Phang, Miguel Flores-Bellver, Julie Lang, Adam Green, Rajeev Vibhakar, M. Eric Kohler, Sujatha Venkataraman

## Abstract

Diffuse midline glioma (DMG) and pediatric high-grade glioma (pHGG) are devastating brain tumors with limited therapeutic options. Recent advances in chimeric antigen receptor (CAR) T-cell therapy highlight the need to identify additional therapeutic targets across molecularly distinct gliomas. Here, we identify CD99 as a highly expressed yet underappreciated immunotherapeutic target in both H3K27M-mutant (MT) DMG and H3-wildtype (WT) pHGG. We engineered a second-generation CD99-directed CAR incorporating a single-chain variable fragment recognizing a membrane-proximal epitope and a 4-1BB costimulatory domain (10D1-BBζ). Although intracerebroventricular administration of 10D1 CAR T cells induced durable tumor regression in DMG models, systemic efficacy was limited, in part, by CD99-mediated fratricide. CRISPR/Cas9-mediated CD99 disruption mitigated fratricide and revealed an unexpected functional advantage of retaining low levels of endogenous CD99. Compared with 10D1-CD99KO-neg cells, 10D1-CD99KO-low CAR T cells showed enhanced expansion, cytokine production, and cytotoxicity, along with increased expression of proliferation-associated and NF-κB-regulated genes. 10D1-CD99KO-low CAR T cells achieved durable systemic tumor clearance in H3K27M-MT DMG models and sustained antitumor responses following both systemic and intracerebroventricular administration in an H3-WT pHGG model. Independent shRNA-mediated CD99 suppression further validated the therapeutic benefit of partial antigen reduction. Collectively, these findings establish CD99 as a promising immunotherapeutic target with potential applicability across distinct H3 mutational backgrounds and identify partial antigen suppression, rather than complete elimination, as a potentially advantageous strategy for engineering fratricide-resistant CAR T cells.

## Introduction

Diffuse midline glioma (DMG), H3K27-altered, is an aggressive pediatric central nervous system (CNS) tumor that predominantly arises in the pons and thalamus, with a median overall survival of 9-12 months and limited long-term survival (1, 2). In most pediatric DMGs, the H3K27M oncohistone disrupts polycomb repressive complex 2-mediated H3K27 trimethylation, resulting in widespread epigenetic and transcriptional dysregulation that impairs cellular differentiation and promotes tumorigenesis (3–5). The defining molecular hallmark of DMG is a lysine-to-methionine substitution at histone H3 lysine 27 (H3K27M), occurring in either H3F3A (H3.3) or HIST1H3B/C (H3.1). Histone H3-wildtype pediatric high-grade gliomas (H3-WT pHGGs) arising in midline structures represent a distinct but similarly challenging group of tumors with limited therapeutic options. Despite advances in understanding the molecular landscape of these tumors, durable disease control remains a major unmet clinical need (4–6).

Chimeric antigen receptor (CAR) T-cell therapy has transformed the treatment of hematologic malignancies and is emerging as a promising therapeutic approach for pediatric brain tumors (7, 8). Pioneering clinical studies of B7-H3-directed CAR T cells administered intracerebroventricularly and GD2-directed CAR T cells delivered systemically and intracranially have demonstrated encouraging clinical and radiographic responses in patients with diffuse intrinsic pontine glioma (DIPG) and H3K27M-mutant (K27M-MT) DMG (9–11). These studies have established a clinical foundation for cellular immunotherapy in pediatric brain tumors and informed strategies for CAR T-cell delivery, persistence, and management of tumor-associated neuroinflammation. Importantly, the ability to deliver CAR T cells directly into the CNS may expand the repertoire of therapeutically accessible antigens, including those whose expression on normal peripheral tissues might otherwise constrain systemic targeting (11, 12). Notably, the preferential expression of GD2 in K27M-MT gliomas highlights the importance of identifying additional therapeutic antigens that extend CAR T-cell therapy to H3-WT pHGG (13).

CD99 (MIC2) is a 32-kDa transmembrane glycoprotein involved in cell adhesion, migration, and differentiation (14–16). Although expressed on normal hematopoietic, endothelial, and thymic populations, CD99 is highly expressed in several malignancies yet remains an underappreciated immunotherapeutic target (15, 17–19). Previous cell-surface antigen profiling identified CD99 expression in K27M-MT DMG(13, 20). We subsequently showed elevated CD99 expression in primary DMG specimens compared with normal brain tissue. We established that H3K27M oncohistone contributes to its transcriptional upregulation; furthermore, CD99 inactivation impaired tumor growth by promoting cellular differentiation. We developed a therapeutic anti-CD99 antibody, 10D1, that recognizes a membrane-proximal epitope, induces apoptosis, suppresses tumor growth, and enhances the therapeutic activity of radiotherapy in preclinical DMG models (13). These findings established a biological and therapeutic rationale for incorporating the 10D1 binding domain into a CAR construct. In the present study, we identified CD99 as a highly expressed surface antigen in both K27M-MT DMG and H3-WT pHGG cells, although expression was approximately twofold lower in H3-WT cells. These findings support the potential of CD99 as a therapeutic target across distinct H3 mutational backgrounds.

A distinct challenge in developing CD99-directed CAR T cells is endogenous CD99 expression on effector T cells, which can cause antigen-dependent fratricide and compromise product viability, expansion, and persistence. Similar challenges have been encountered with CAR T cells targeting T-cell-associated antigens, including CD7 and CD5, prompting the development of pharmacological and genetic strategies to mitigate fratricide (21–24). In this study, we developed a second-generation 10D1-based CD99-directed CAR and evaluated its therapeutic activity against K27M-MT DMG and H3-WT pHGG models. We investigated systemic and locoregional delivery, transient pharmacological inhibition of CAR signaling, and genetic modulation of endogenous CD99 to determine how mitigating fratricide affects CAR T-cell fitness and therapeutic durability. Our findings establish the preclinical therapeutic potential of CD99-directed cellular immunotherapy and identify partial antigen suppression as a strategy for generating functionally enhanced, fratricide-resistant CAR T cells.

## Results

### CD99 is an immunotherapy target in H3K27M-mutant DMG and H3-wildtype pHGG

To identify candidate immunotherapy targets, including those shared across distinct H3 mutational backgrounds, flow cytometry was used to profile cell-surface antigen expression in histone3 K27M-mutant (K27M-MT) diffuse midline glioma (DMG) and H3-wildtype (H3-WT) pediatric high-grade glioma (pHGG) cells. A commercially available antibody panel (BioLegend) targeting 370 human cell-surface proteins, including IgG controls, was used for screening. The percentage of antigen-positive cells was determined after normalization to the respective antibody isotype. This screening identified the top 10% of highly expressed antigens as potential targets (Figure 1A), with the complete list provided in Supplemental Table S1A. The absence of the brain-irrelevant antigen CD19 served as an internal reference to validate the screen results. Among our top hits, we validated previously reported antigens, specifically GD2, which is notably highly expressed in K27M-MT tumors(10, 13).

**Figure 1.**
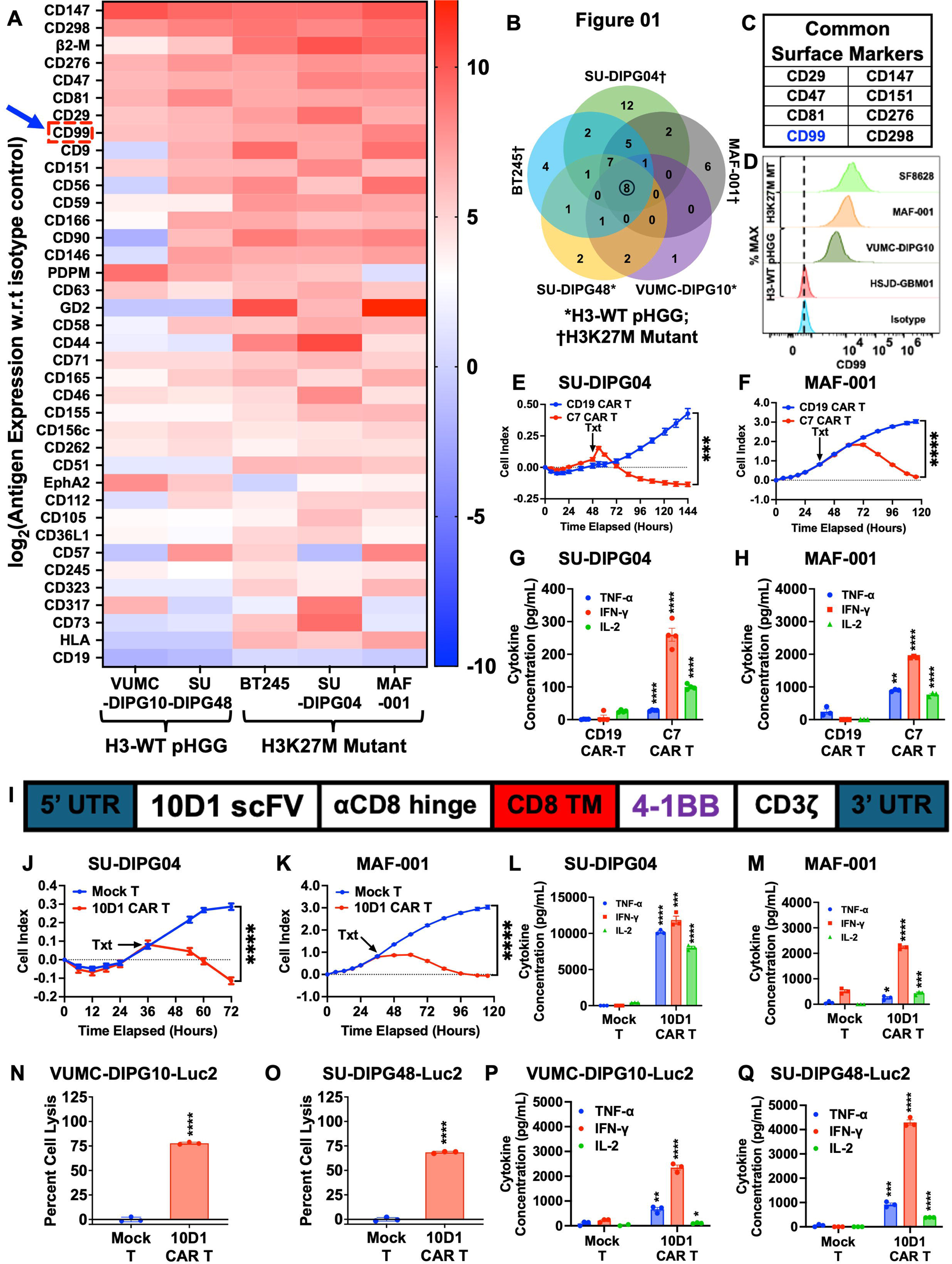
Identification and functional validation of CD99 as a CAR T cell target across pediatric pontine glioma subtypes. (**A-D**) *Surface antigen profiling and validation of CD99 expression in pediatric glioma cell lines.* (**A**) Heatmap showing the top 10% of expressed surface antigens in H3K27M-mutant diffuse midline glioma (K27M-MT DMG) and histone H3 wild-type pediatric high-grade glioma (H3-WT pHGG) cell lines, identified using the BioLegend human cell surface marker panel and normalized to their respective isotype controls. (**B** and **C**) Venn diagram and summary of the 8 shared antigens identified among the top 5% of expressed surface antigens across both glioma subtypes. (**D**) Flow cytometric analysis of CD99 surface expression in K27M-MT (SF8628 and MAF-001), H3-WT (VUMC-DIPG10), and HSJD-GBM01 tumor cells. (**E-H).** Functional characterization of C7 CAR T cells compared with CD19 CAR T cells against SU-DIPG04 (**E** and **G**) and MAF-001 (**F** and **H**) cells. (**I**) Schematic of the second-generation 10D1 CAR construct comprising the 10D1 scFv, CD8 transmembrane domain, 4-1BB costimulatory domain, and CD3ζ signaling domain. (**J-M**) Functional characterization of 10D1 CAR T cells compared with mock T cells against K27M-MT DMG cell lines SU-DIPG04 (**J** and **L**) and MAF-001 (**K** and **M**). (**N-Q**) Functional characterization of 10D1 CAR T cells against H3-WT pHGG cell lines VUMC-DIPG10-Luc2 (**N** and **P**) and SU-DIPG48-Luc2 (**O** and **Q**). Cytotoxicity was assessed using the xCELLigence (**E, F, J, and K**) or luciferase-based (**N** and **O**) assays. TNF-α, IFN-γ, and IL-2 levels in culture supernatants were quantified following 24-hour coculture of the indicated CAR T cells with the respective tumor cells (**G, H, L, M, P, and Q**). Data are presented as mean ± SEM. Functional characterization was performed at an effector-to-target (E:T) ratio of 1:1 using matched donors. *In vitro* cytokine assays and cell-killing assays were performed with at least three (*n* ≥ 3) and four (*n* ≥ 4) technical replicates, respectively. Statistical significance was determined using an unpaired Student’s *t*-test or two-way ANOVA with the Geisser-Greenhouse correction, as appropriate. \**P* < 0.05; \*\**P* < 0.01; \*\*\**P* < 0.001; \*\*\*\**P* < 0.0001.

Given that strong tumor antigen expression enhances CAR T cell efficacy, data were further analyzed for antigens expressed at least 5-fold (log_2_(5)) higher than their respective isotypes and commonly present at higher levels in the K27M-MT DMG and H3-WT pHGG cells (Figure 1B). This analysis identified eight antigens that were consistently highly expressed in both groups: CD29, CD147, CD47, CD151, CD298, CD81, CD276, and CD99 (Figure 1C). Several of these antigens have been examined previously in DMG profiling studies (13). CD29, CD147, CD151, and CD298 have been detected in earlier surfaceome and transcriptomic analyses, although they have not been systematically evaluated as immunotherapy targets (25). CD81 has been identified as a target in GBM. Still, its rapid cycling between the cell surface and intracellular compartments limits the availability of stable antigen, making it a difficult immunotherapy target (26, 27). While CD298 has been used as a marker for glioblastoma visualization, CD276 (B7-H3) has also been explored in DMG. Notably, B7-H3 has received considerable attention as a potential therapeutic target; however, clinical studies have yet to demonstrate clear therapeutic efficacy (28–33). Although previous cell-surface protein profiling identified CD99 expression in K27M-MT DMG, its therapeutic potential remained unexplored (13). Our screening identified CD99 as a shared candidate therapeutic target across both K27M-MT DMG and H3-WT pHGG cells. Flow cytometry and IHC confirmed high CD99 expression in both subtypes, with approximately two-fold higher expression in K27M-MT cells (Figure 1D; Supplemental Figure 1, A-B). In contrast, the lack of CD99 expression in pediatric GBM cells harboring H3-WT (HSJD-GBM01) supports the notion that high CD99 expression characterizes the pontine glioma models examined in this study (Figure 1D). Consistent with this, we previously demonstrated that increased CD99 expression in K27M-MT DMG cells was partially attributable to the presence of the oncohistone K27M-MT(20). Notably, blocking CD99 with a novel antibody significantly improved survival in K27M-MT DMG xenograft models, highlighting its potential as a target (20).

Building on this success, the next objective was to generate CD99-targeting CAR T cells. A second-generation CD99-CAR was developed incorporating a CD8 transmembrane domain, a 4-1BB costimulatory domain, and a CD3ζ signaling domain, using the previously published C7A CD99-targeting single-chain variable fragment (scFv) (C7-BBζ) (34). In vitro, these human C7-BBζ CAR T (*denoted as C7 CAR T*) cells demonstrated cytolytic activity and increased cytokine production when cocultured with DMG cells (Figure 1, E-H and Supplemental Figure S1, C-H), with no such activity observed with irrelevant CD19-BBζ CAR T (scFv: FMC63, *denoted as CD19 CAR T*) cells. In contrast, C7 CAR T cells showed no detectable functional activity toward the normal human astrocytes (NHA) cells (Supplemental Figure 1, I-J). These results support CD99 as a potential immunotherapy target in DMG.

### 10D1 CAR T cells exhibit enhanced surface expression and broad antitumor activity against K27M-MT DMG and H3-WT pHGG in vitro

Given the relatively low surface expression of the C7 CAR, which could potentially limit its therapeutic efficacy, an alternative CD99-binding domain, 10D1, was explored. The 10D1 antibody recognizes a membrane-proximal epitope of CD99 and had previously demonstrated target-dependent activity in DMG models (20). The resulting second-generation CAR contained the 10D1-derived scFV, a CD8 hinge and transmembrane domain, 4-1BB costimulation, and a CD3ζ signaling domain (10D1-BBζ; Figure 1I). Compared with C7 CAR T, these 10D1-BBζ CAR T (denoted as 10D1 CAR T) cells showed substantially higher transduction efficiency and CAR surface density. CAR transduction efficiency and expression detected with an anti-G4S linker antibody and recombinant CD99-Fc, respectively, were reproducible across independent donor T-cell preparations (Supplemental Table S2 and Figure S2, A-C).

In real-time impedance assays, 10D1 CAR T cells killed K27M-MT-expressing BT245 cells in an effector-to-target ratio-dependent manner, with greater activity at ratios of 1:1 and 2:1 than at 0.25:1 or 0.5:1 (Supplemental Figure S2D). Similar cytotoxicity was observed against additional K27M-MT DMG models with varying levels of CD99 expression (20), including SU-DIPG04 and MAF-001 (Figure, 1J-K; Supplemental Figure, S2E-H). Tumor-cell killing was accompanied by increased TNF-α, IFN-γ, and IL-2 release compared with mock-transduced T (*denoted as Mock T*) cells (Figure 1, L-M; Supplemental Figure S2, I-L).

To examine the transcriptional response to tumor engagement, we enriched human CD45-positive T cells after 24 hours of coculture with BT245 cells and analyzed them by bulk RNA sequencing. Compared with mock T cells exposed to the same tumor cells, 10D1 CAR T cells showed enrichment of proliferative programs and increased expression of NF-κB-regulated genes (Supplemental Figure S2M; Supplemental Table S3). Thus, engagement of K27M-MT DMG cells activated both cytotoxic and transcriptional responses in the 10D1 product.

The antitumor activity of 10D1 CAR T cells was evaluated against H3-WT pHGG models, including VUMC-DIPG10-Luc2 and SU-DIPG48-Luc2. In vitro, 10D1 CAR T cells demonstrated increased cytolytic activity against both H3-WT pHGG cell lines, as evidenced by reduced tumor-cell luminescence following 24-hour coculture (Figure 1, N-O). Tumor-cell killing was accompanied by cytokine production, albeit to a lesser extent than that observed in K27M-MT DMG models (Figure 1, P-Q); nevertheless, 10D1 CAR T cells retained functional activity against H3-WT pHGG. Thus, engagement of both K27M-MT and H3-WT pHGG tumor cells elicited cytotoxic responses in 10D1 CAR T cells.

### Systemic 10D1 CAR T-cell therapy induces transient tumor control in K27M-mutant DMG and is potentiated by radiotherapy

We evaluated systemic 10D1 CAR T-cell therapy in orthotopic pontine xenografts established with K27M-MT-expressing HSJD-DIPG007-Luc2 (Figure 2, A-C, Supplemental Figure S3, A-F) and SU-DIPGXIII*-Luc2 cells (Figure 2, D-F; Supplemental Figure S4, G-L). After tumor establishment was confirmed by bioluminescence imaging (BLI), mice were randomized by tumor burden and received a single tail-vein infusion of 15 × 10 CAR-positive 10D1 cells, mock T cells, or CD19 CAR T cells, as indicated (Figure 2, A and D). In both xenograft models, 10D1 CAR T cells effectively reduced tumor burden. Consistent with the longitudinal bioluminescence imaging data, quantification of total photon flux at representative time points (days 12 and 9 post-treatment in the HSJD-DIPG007-Luc2 and SU-DIPGXIII*-Luc2 models, respectively) demonstrated significantly lower tumor burden in mice treated with 10D1 CAR T cells compared with Mock T cell-treated controls (Figure 2B). Although treatment with 10D1 CAR T prolonged survival compared with their respective controls, all treated tumors ultimately relapsed (Figure 2, B, C, E and F; Supplemental Figure S3, A-C and G-J).

**Figure 2.**
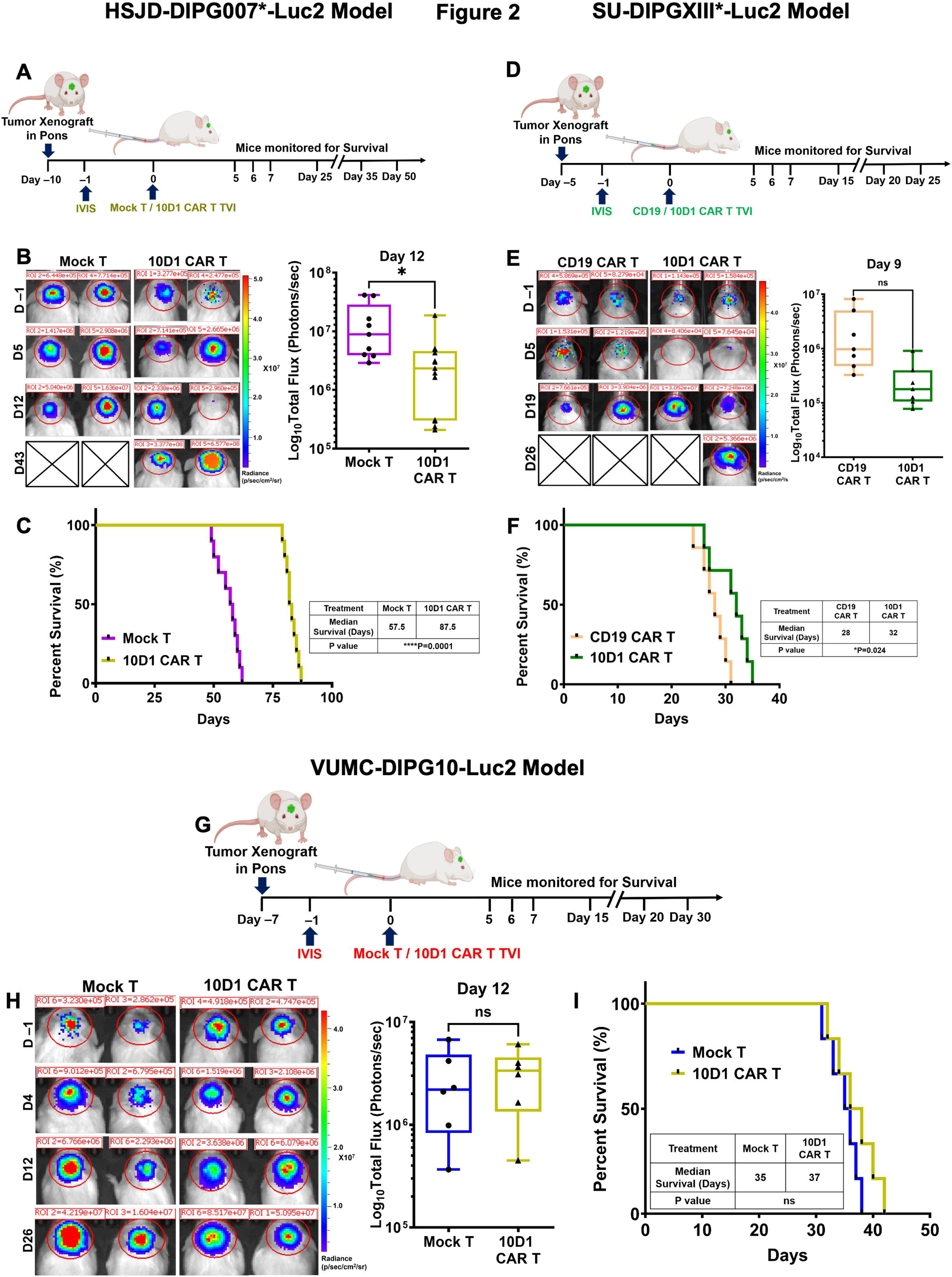
In vivo antitumor activity of systemically administered 10D1 CAR T cells in orthotopic pontine xenograft models. (**A-I**) Therapeutic evaluation of 10D1 CAR T cells in K27M-MT HSJD-DIPG007-Luc2 (**A-C**), SU-DIPGXIII*-Luc2 (**D-F**), and H3-WT VUMC-DIPG10-Luc2 (**G-I**) orthotopic pontine xenograft models. (**A, D, and G**) For the respective models, experimental schematics showing treatment with a single tail vein infusion of 15 × 10 10D1 CAR⁺ T cells or an equivalent number of mock T cells (**A** and **G**) or CD19 CAR⁺ T cells (**D**). (**B, E, and H**) Representative longitudinal bioluminescence images and quantification of total photon flux on days 12 (**B** and **H**) and 9 (**E**) post-treatment. (**C**) Kaplan-Meier survival curves for HSJD-DIPG007-Luc2, with corresponding median survival times (n = 9 mice per Mock T cell group and n = 10 mice per 10D1 CAR T cell treatment group for each experimental condition), (**F**) Kaplan-Meier survival curves for SU-DIPGXIII*-Luc2, with corresponding median survival times (n = 7 mice per Mock T cell group and n = 7 mice per 10D1 CAR T cell group for each experimental condition) and (**I**) Kaplan-Meier survival analysis of VUMC-DIPG10-Luc2, showing survival curves and corresponding median survival times (n = 6 mice per Mock T cell group and n = 6 mice per 10D1 CAR T cell treatment group for each experimental condition). Box plots show the median, range, and individual data points. Statistical significance was determined by an unpaired Student’s t-test (**B, E, and H**) or a log-rank (Mantel-Cox) test (**C, F, and I**). ns, not significant.

To determine whether relapse reflected tumor target antigen loss, we examined tumors collected at endpoint. Residual HSJD-DIPG007-Luc2 and SU-DIPGXIII*-Luc2 tumors retained detectable CD99 after 10D1 treatment (Supplemental Figure S3, D-F, J-L). Relapse after systemic therapy therefore occurred without loss of the target antigen detectable by immunohistochemistry. Nonspecific binding to normal cells was ruled out by the negative CD99 staining in the normal cerebellum and cortex of the pons in tumor-bearing mice (Supplementary Figure S3M).

To determine whether the broad in vitro activity of 10D1 CAR T cells translated into in vivo efficacy in H3-WT pHGG, we evaluated their antitumor activity in an orthotopic VUMC-DIPG10-Luc2 model. Unlike the transient tumor control and survival benefit observed in K27M-MT tumors, 10D1 CAR T-cell treatment did not consistently reduce tumor burden as evidenced by the longitudinal BLI data or prolong survival in VUMC-DIPG10-Luc2-bearing mice, and there was no apparent difference in body weight between the treatments. (Figure 2, G-I, Supplementary Figure S4, A-C). Notably, VUMC-DIPG10-Luc2 cells expressed lower CD99 levels, consistent with the association between H3K27M mutations and increased CD99 expression (43). At this stage, the basis for the limited in vivo response was not apparent and could reflect reduced antigen density, tumor-intrinsic factors, or both.

Because radiotherapy (RT) remains the standard-of-care treatment for DMG, we next investigated whether focal RT could enhance the antitumor activity of 10D1 CAR T cells and extend tumor control in the BT245-Luc2 model. Consistent with our previous findings, a single infusion of 10D1 CAR T cells reduced tumor burden and prolonged survival; however, tumors ultimately recurred despite initial responses (Supplemental Figure S5, A-E). Notably, recurrent tumors retained high CD99 expression (Supplemental Figure S5, F-H). Administration of a single 3 Gy dose of radiation followed by 10D1 CAR T-cell therapy further delayed tumor progression and extended survival compared with either treatment alone (Supplemental Figure S5, I-L). In the radiation-alone group, body weight declined progressively during later stages of disease progression, suggesting that weight loss was primarily associated with increasing tumor burden rather than radiation-induced toxicity (Supplemental Figure S5M). Collectively, these findings show that radiotherapy enhances the antitumor efficacy of 10D1 CAR T cells, improving tumor control and delaying disease progression relative to either modality alone.

### Intracerebroventricular (Lateral ventricle) delivery achieves durable tumor clearance with minimal systemic T-cell toxicity despite reduced CAR T-cell viability

We next administered 3 × 10 CAR-positive 10D1 or mock T cells into the lateral ventricle (LV) (20) of mice bearing pontine BT245-Luc2 (Figure 3, A-C, Supplemental Figure S6, A-C) or SU-DIPGXIII*-Luc2 xenografts (Figure 3, D-F, Supplemental Figure S6, D-F). This method of delivery is analogous to delivering CAR T in the clinical setting using an Ommaya reservoir (35). 10D1 CAR T cells exhibited antitumor activity in both xenograft models. This was further supported by quantification of total photon flux at representative post-treatment time points (day 18 for BT245-Luc2 and day 14 for SU-DIPGXIII*-Luc2), which revealed significantly lower tumor-associated bioluminescence in 10D1 CAR T cell-treated mice relative to Mock T cell-treated controls (Figure 3B, E). Tumors subsequently became undetectable by bioluminescence imaging, and all mice treated with 10D1 CAR T cells survived for more than 250 days without evidence of relapse or sustained weight loss (Figure 3, C and F; Supplemental Figure S5, A-F).

**Figure 3.**
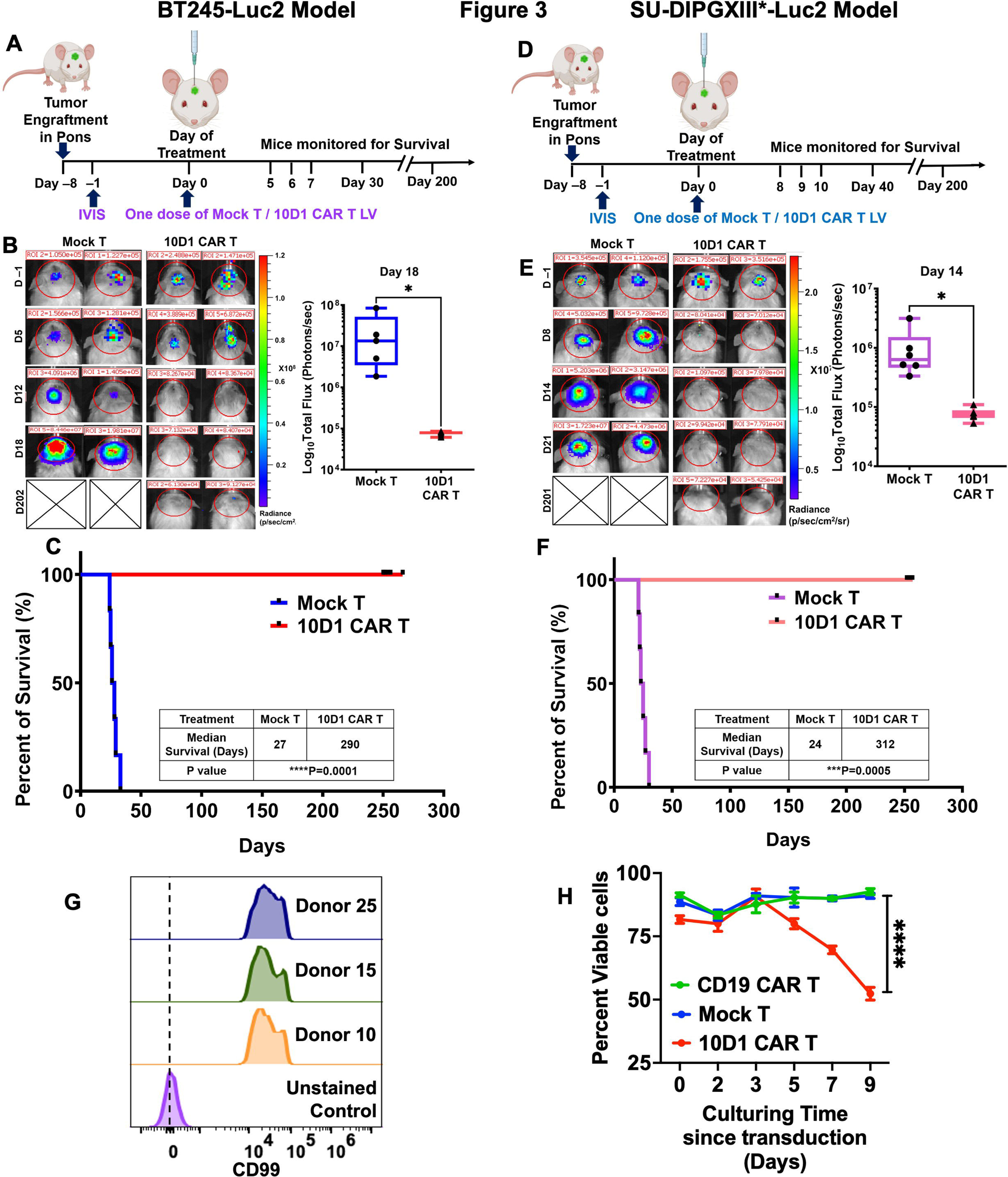
In vivo antitumor activity of locoregionally administered 10D1 CAR T cells and evidence of CAR T cell fratricide. (**A-F**) Therapeutic evaluation of 10D1 CAR T cells in BT245-Luc2 (**A-C**) and SU-DIPGXIII*-Luc2 (**D-F**) orthotopic pontine xenograft models. (**A** and **D**) Experimental schematics showing treatment with a single intracerebroventricular infusion into the lateral ventricle of 3 × 10 10D1 CAR⁺ T cells or an equivalent number of mock T cells. (**B** and **E**) Representative longitudinal bioluminescence images and quantification of total photon flux on days 18 (**B**) and 14 (**E**) post-treatment. (**C**) Kaplan-Meier survival curves for BT245-Luc2 with corresponding median survival times (n=6 mice per Mock T cell group and n=6 mice per 10D1 CAR T cell group for each experimental condition) and (**F**) Kaplan-Meier survival analysis of SU-DIPGXIII*-Luc2, depicting survival curves and corresponding median survival times (n=6 mice per Mock T cell group and n= 6 mice per 10D1 CAR T cell group under each experimental condition). (**G** and **H**) Assessment of CD99 expression and CAR T cell fratricide. (**G**) Flow cytometric analysis of CD99 surface expression on human T cells from healthy donors. (**H**) Viability of mock, CD19, and 10D1 CAR T cells following respective CAR transduction, assessed by trypan blue exclusion over time. Box plots show the median, range, and individual data points. Statistical significance was determined by an unpaired Student’s t-test (**B** and **E**), a log-rank (Mantel-Cox) test (**C** and **F**), or 2-way ANOVA with Geisser-Greenhouse correction (**H**). \**P* < 0.05; \*\*\**P* < 0.001; \*\*\*\**P* < 0.0001. Data for biological triplicates are presented as mean ± SEM (**H**).

The difference between systemic and locoregional treatment prompted us to investigate CAR T-cell fitness. As human donor T cells express surface CD99 (Figure 3G), expression of the CD99-targeted 10D1 CAR created the potential for self-recognition and fratricide. Consistent with this possibility, 10D1 CAR T cells exhibited a significant decrease in viability compared with mock T and CD19 controls (Figure 3H). These findings suggest that CD99-dependent fratricide compromises product fitness and may contribute to the limited persistence and durability observed following systemic administration.

The finding that donor-derived T cells express CD99 and undergo fratricide following 10D1 CAR expression prompted us to assess the potential consequences of CD99 targeting on normal human T-cell populations in vivo. To address this question, we used a DIPG humanized mouse model and evaluated the effects of lateral ventricle-delivered 10D1 CAR T cells on endogenous human immune cells following the strategy in Supplementary Figure S7A. Human T cells isolated from the lymph nodes and spleens of humanized mice were used to generate 10D1 CAR T cells as previously described (36)

Notably, lymph node-derived CAR T cells exhibited significantly greater expansion and enhanced tumor cell lysis compared with spleen-derived CAR T cells and were therefore selected for subsequent in vivo studies (Supplementary Figure 7, B and C). In a second cohort of humanized mice, after confirming human immune cell chimerism (Supplementary Figure S7D) and pons tumor engraftment, mice were randomized based on both chimerism levels and tumor flux intensity to ensure comparable immune reconstitution across treatment groups (Supplementary Figure S7E). Mice subsequently received a single dose of 3 × 10 mock T or 10D1 CAR T cells delivered into the lateral ventricle. Five days after treatment, despite reduced tumor burden (Supplementary Figure S7, E and F), peripheral blood analysis showed no significant changes in circulating human T-cell frequencies or CD99-expressing T-cell populations, while B-cell populations increased. (Supplementary Figure S7, G-I). Furthermore, no significant depletion of human T, B, and Myeloid cells was observed in the brain, lymph nodes, or spleen collected at the predetermined study endpoint (Supplementary Figure S7, J-L). Collectively, these findings suggest that LV-administered 10D1 CAR T cells mediate antitumor activity without significantly depleting normal human T-cell populations, providing preliminary evidence of a favorable safety immune profile in this humanized model.

### Transient pharmacologic inhibition reduces fratricide but does not prevent relapse

We then investigated whether transient suppression of CAR signaling during manufacturing could preserve 10D1 CAR T-cell viability and function. T cells were transduced and expanded in the presence of ibrutinib and dasatinib using a previously described pharmacologic inhibition (PI) protocol to generate 10D1-PI CAR T cells (Figure 4A) (24). Treatment reduced detectable CAR expression and improved viability during ex vivo expansion while the inhibitors were present (Figure 4B; Supplemental Figure S8A). After drug withdrawal, protected 10D1 cells retained cytotoxicity and cytokine production against K27M-MT HSJD-DIPG007 cells (Figure 4, C-F) as well as H3-WT pHGG cells (Figure 4, G-J). They also maintained greater tumor-cell control than untreated 10D1 CAR T cells during repeated challenge (Figure 4, K-N).

**Figure 4.**
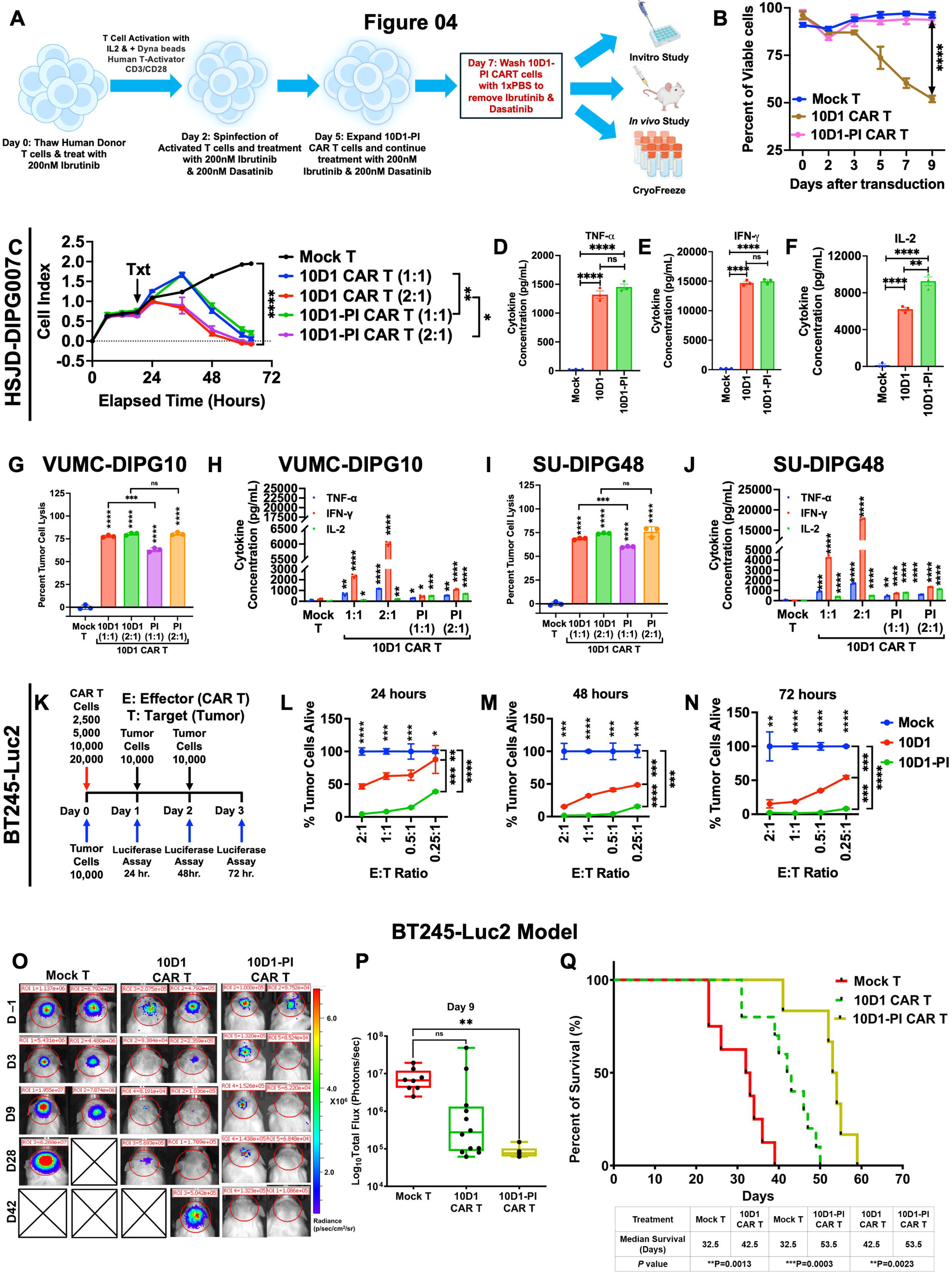
In vitro and in vivo functional assessment of 10D1 CAR T cells following pharmacological inhibition of CAR signaling. (**A** and **B**) Pharmacological inhibition (PI) of CAR signaling during 10D1 CAR T cell expansion. (**A**) Schematic of the pharmacological inhibition strategy using dasatinib and ibrutinib, showing the timeline of drug exposure during CAR T cell expansion and subsequent functional assays. (**B**) Viability of 10D1 CAR T cells expanded with or without PI, assessed by trypan blue exclusion. (**C-J**) Functional characterization of PI-treated (10D1-PI) and untreated 10D1 CAR T cells against K27M-MT HSJD-DIPG007 (**C-F**) and two H3-WT pHGG cell lines, VUMC-DIPG10 (**G** and **H**) and SU-DIPG48 (**I** and **J**). Cytotoxicity was assessed using the xCELLigence (**C**) or luciferase-based (**G** and **I**) assays. TNF-α, IFN-γ, and IL-2 levels in culture supernatants were quantified following 24-hour coculture of the indicated CAR T cells with the respective tumor cells (**D-F, H, and J**). (**K-N**) Assessment of sustained antitumor activity following repeated tumor challenge. (**K**) Experimental schematic of the sequential tumor rechallenge assay protocol followed. (**L-N**) Longitudinal assessment of tumor control following repeated tumor challenge. (**O-Q**) Therapeutic evaluation of PI-treated and untreated 10D1 CAR T cells in the BT245-Luc2 orthotopic pontine xenograft model. Following tumor establishment, mice received a single tail vein infusion of 10 × 10 PI-treated or an equivalent number of untreated 10D1 CAR T cells. (**O** and **P**) Representative longitudinal bioluminescence images and quantification of total photon flux on day 9 post-treatment. (**Q**) Kaplan-Meier survival analysis of BT245-Luc2, showing survival curves and corresponding median survival times (n=8 mice per Mock T cell group and n=6 mice per 10D1-PI CAR T cell group under each experimental condition). Data are presented as mean ± SEM. Cell proliferation assays were performed as biological triplicates (**B**). *In vitro* cytokine assays and cell-killing assays were performed with at least three (*n* ≥ 3) and four (*n* ≥ 4) technical replicates, respectively. Statistical significance was determined by an unpaired Student’s t-test, 2-way ANOVA with Geisser-Greenhouse correction, or a log-rank (Mantel-Cox) test for survival comparisons (**Q**). \**P* < 0.05; \*\**P* < 0.01; \*\*\**P* < 0.001; \*\*\*\**P* < 0.0001. ns, not significant. Box plots show the median, range, and individual data points (**P**).

In both xenograft models, treatment with 10D1 CAR T cells reduced tumor burden, as evidenced by longitudinal bioluminescence imaging. Quantitative analysis at representative time points (days 12 and 9 post-treatment for HSJD-DIPG007 and SU-DIPGXIII*, respectively) revealed significantly lower total photon flux in 10D1 CAR T cell-treated mice compared with Mock T cell-treated controls (Figure 2B).

In mice bearing orthotopic BT245-Luc2 tumors, a single systemic infusion of 10 × 10 pharmacologically protected 10D1-PI CAR T cells improved early tumor control as evidenced by longitudinal bioluminescence imaging. Quantitative analysis at a representative time point, Day 18 post-treatment, revealed significantly lower total photon flux in 10D1-PI CAR T cell-treated mice compared with Mock T or 10D1 untreated controls and also extended survival compared with untreated 10D1 CAR T cells (Figure 4, O-Q; Supplemental Figure S8, B-E). Tumors nevertheless relapsed. This indicates that transient pharmacologic inhibition reduced the functional consequences of fratricide but was insufficient to maintain durable systemic tumor control in this model.

### CRISPR/Cas9-mediated CD99 disruption generates viable CD99-low and CD99-negative CAR T-cell products

To harness the therapeutic potential of CD99 targeting and mitigate CD99-driven fratricide, we next used CRISPR/Cas9 ribonucleoprotein complexes to disrupt CD99 in human T cells. Flow cytometric analysis following CD99 editing revealed that approximately 45-50% of T cells exhibited reduced or undetectable surface CD99 expression.

Following CD99 editing, 10D1 transduction, and expansion, CAR T cells were sorted according to residual surface CD99 expression into 10D1-CD99KO-Negative (*denoted as 10D1-CD99KO-neg*) and 10D1-CD99KO-Low (*denoted as 10D1-CD99KO-low*) CAR T populations (Figure 5A; Supplemental Figure S9A). Following sorting, the combined recovery of the CD99-low and CD99-negative populations was approximately 30% of the starting cell population.

**Figure 5.**
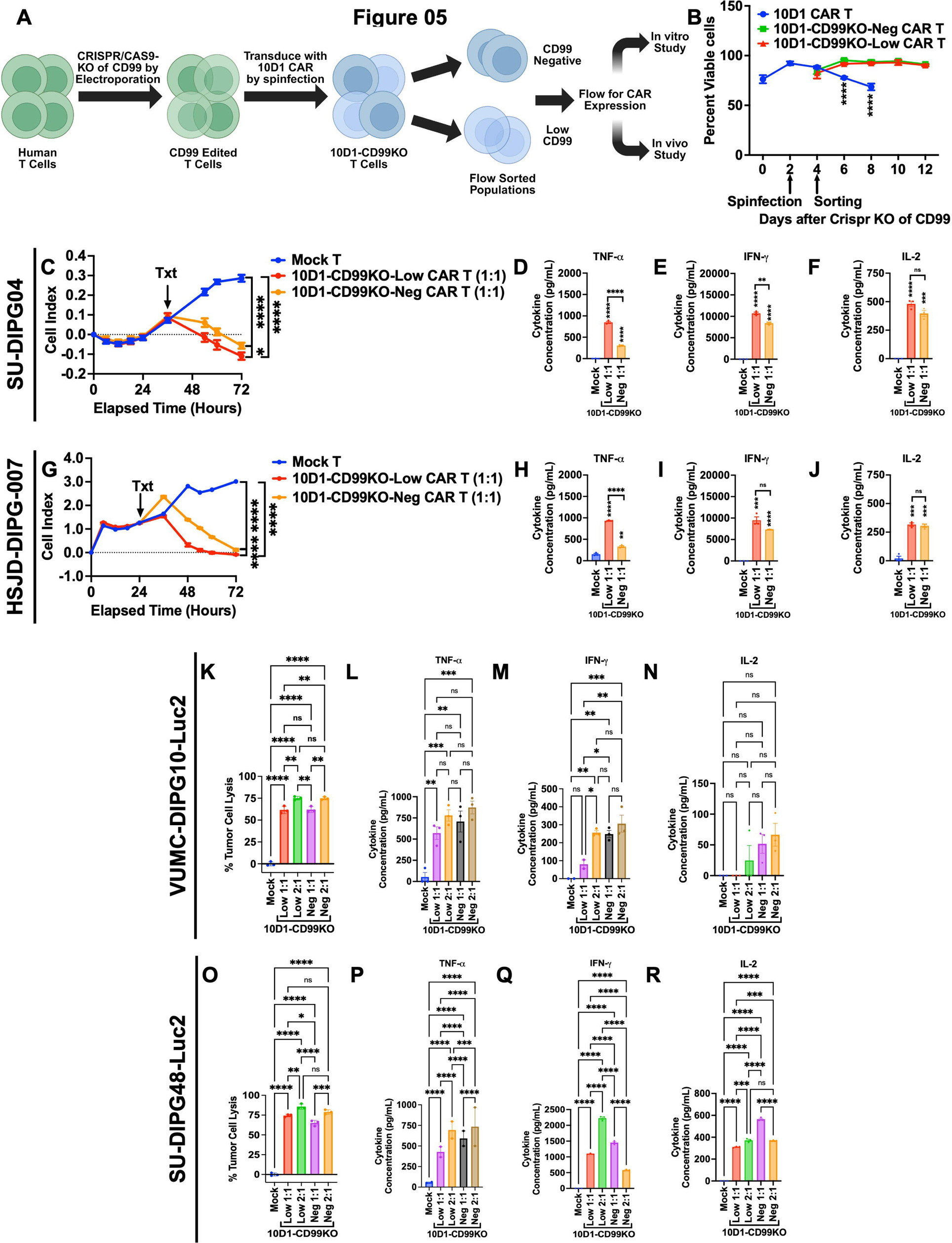
In vitro functional characterization of 10D1 CAR T cells following CRISPR/Cas9-mediated CD99 knockout. (**A**) Experimental workflow for the generation of CD99-edited 10D1 CAR T cells. Following CRISPR/Cas9-mediated CD99 editing and CAR transduction, cells were sorted based on CD99 surface expression into CD99-positive (unedited), CD99-negative (10D1-CD99KO-neg), and CD99-low (10D1-CD99KO-low) populations for subsequent functional characterization. (**B**) Viability of mock, unedited 10D1, 10D1-CD99KO-neg, and 10D1-CD99KO-low CAR T cells at the indicated time points before and after transduction, assessed by trypan blue exclusion. (**C-L**) Functional characterization of CD99-edited and unedited 10D1 CAR T cells against K27M-MT DMG cell lines SU-DIPG04 (**C-F**) and HSJD-DIPG007 (**G-J**) and the H3-WT pHGG cell line SU-DIPG48 (**K** and **L**). Cytotoxicity was assessed using the xCELLigence assay at the indicated effector-to-target ratios (**C** and **G**) or a luciferase-based assay (**K**). TNF-α, IFN-γ, and IL-2 levels in culture supernatants were quantified following coculture of the indicated CAR T cell populations with the respective tumor cells (**D-F, H-J, and L**). Data are presented as mean ± SEM. Cell proliferation assays were performed as biological triplicates (**B**). *In vitro* cytokine assays and cell-killing assays were performed with at least three (*n* ≥ 3) and four (*n* ≥ 4) technical replicates, respectively. Statistical significance was determined by an unpaired Student’s t-test, 1-way ANOVA with multiple comparisons, or a log-rank (Mantel-Cox) test for survival comparisons. \**P* < 0.05; \*\**P* < 0.01; \*\*\**P* < 0.001; \*\*\*\**P* < 0.0001. ns, not significant.

To compare the transcriptional and functional properties of these edited products, we performed single-cell RNA sequencing. Both edited populations clustered more closely with each other than with unedited 10D1 CAR T cells (Supplemental Figure S9B; Supplemental Table S4). Consistent with successful mitigation of fratricide, both edited populations maintained >90% viability, whereas unedited 10D1 CAR T cells exhibited a marked loss of viability following transduction (Figure 5B). Furthermore, both edited 10D1-CD99KO-neg and 10D1-CD99KO-low CAR T cells effectively lysed SU-DIPG04 and HSJD-DIPG007 tumor cells and produced TNF-α, IFN-γ, and IL-2 across multiple effector-to-target ratios (Figure 5, C-J; Supplemental Figure S7, C-J). Additionally, both edited 10D1-CD99KO-neg and 10D1-CD99KO-low CAR T cells effectively lysed H3-WT pHGG tumor cells as well and produced TNF-α, IFN-γ, and IL-2 across multiple effector-to-target ratios (Figure 5, K-R). These findings indicate that complete elimination of detectable CD99 expression is not required to prevent CD99-mediated fratricide. Notably, however, the edited 10D1-CD99KO-low population consistently demonstrated greater tumor-cell killing and cytokine production than the 10D1-CD99KO-neg population. Consistent with these functional differences, 10D1-CD99KO-low cells exhibited increased expression of NF-κB-regulated and proliferation-associated genes in the single-cell dataset (Supplemental Figure S9K; Supplemental Table S3). Together, these findings suggested that residual CD99 expression may contribute to optimal CAR T-cell proliferation and effector function, prompting further mechanistic investigation.

These findings raised the possibility that residual CD99 expression promotes CAR T-cell fitness. We next evaluated whether this effect reflects a general requirement for CD99 in CAR T-cell biology or is specific to CD99-directed CAR T cells. To test this, we generated CD19-directed CAR T cells from CD99-high (CD19 CAR T), CD99-low (CD19-CD99KO-low CAR T), and CD99-negative (CD19-CD99KO-neg CAR T) T-cell populations. All three CD19 CAR T-cell products displayed comparable expansion, proliferation, and cytotoxicity against CD19-expressing NALM06-Luc cells, indicating that CD99 expression is not universally required for CAR T-cell activity (Supplementary Figure S9, L-O). Rather, the functional advantage associated with residual CD99 expression appears to be most relevant in the context of CD99-directed CAR T cells. Given the established roles of CD99 in T-cell activation, adhesion, and immunological synapse formation, complete abrogation of CD99 expression may compromise signaling pathways that support optimal expansion and effector function, whereas partial preservation of CD99 may retain these beneficial properties while minimizing fratricide (37–39). This interpretation is consistent with the increased expression of NF-κB-regulated and proliferation-associated genes observed in 10D1-CD99KO-low CAR T cells. Together, these findings suggest that partially reducing, rather than completely eliminating, CD99 may provide an optimal balance between mitigating fratricide and preserving CAR T-cell fitness, although the precise mechanisms remain to be defined.

### 10D1-CD99KO-low CAR T cells induce durable tumor regression in K27M-MT DMG after systemic administration

Given the better expansion, cytokine production, and tumor-cell killing relative to the CD99-negative population, we selected edited 10D1-CD99KO-low CAR T cells for subsequent evaluation in orthotopic BT245-Luc2 (Figure 6, A-C; Supplementary Figure S10, A-C) and SU-DIPGXIII*-Luc2 (Figure 6, D-F; Supplementary Figure S10, D-F) pontine xenograft models. Mice were randomized after tumor establishment and received a single tail-vein infusion of 3 ×

**Figure 6.**
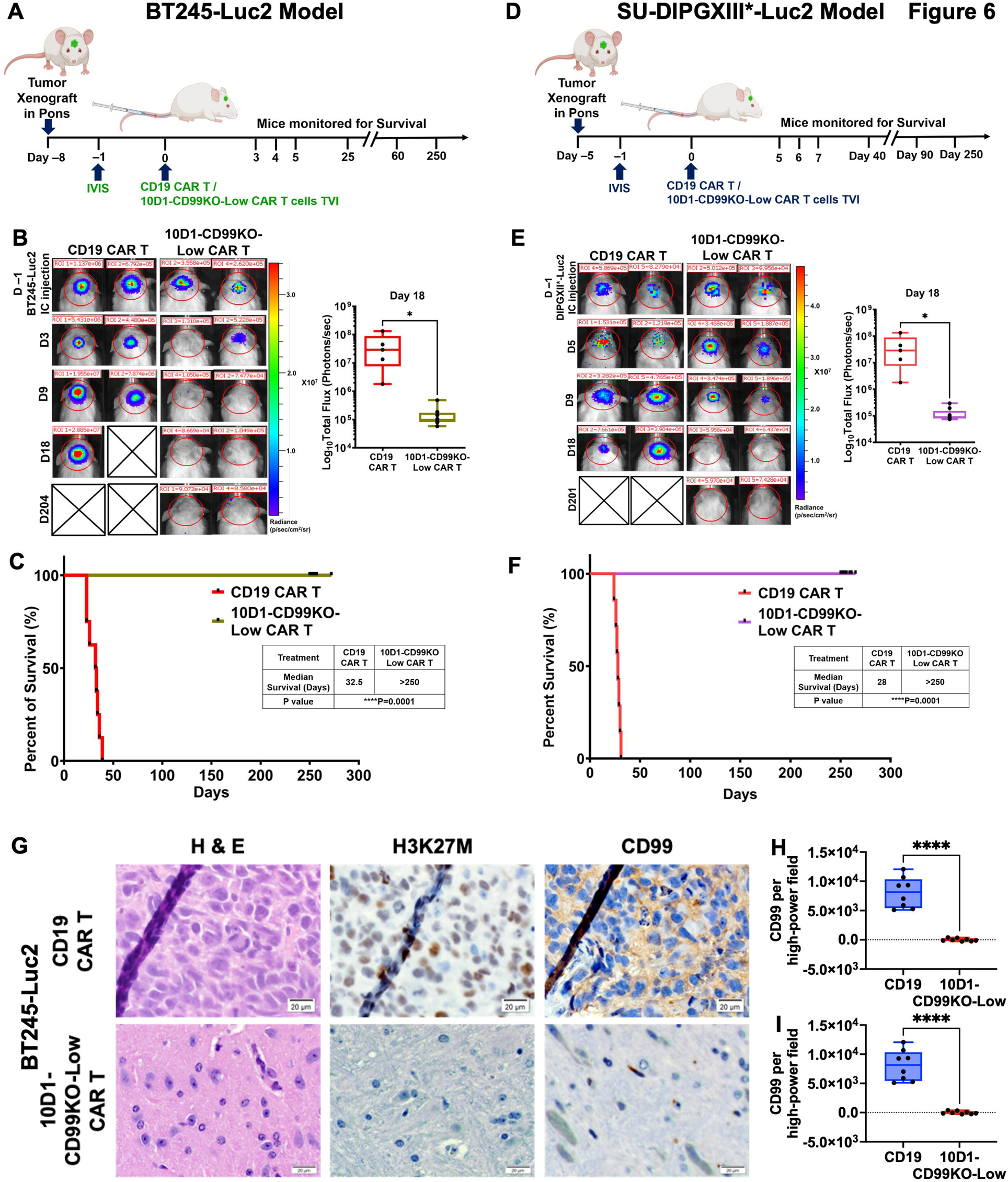
In vivo efficacy of 10D1-CD99KO-low CAR T cells following systemic administration in K27M-MT DMG models. (**A-F**) Therapeutic evaluation of 10D1-CD99KO-low CAR T cells in BT245-Luc2 (**A-C**) and SU-DIPGXIII*-Luc2 (**D-F**) orthotopic pontine xenograft models. (A and D) Experimental schematics showing treatment with a single tail vein infusion of 3 × 10 10D1-CD99KO-low CAR⁺ T cells or an equivalent number of CD19 CAR⁺ T cells. (**B and E**) Representative longitudinal bioluminescence images and quantification of total photon flux on day 18 post-treatment. (**C**) Kaplan-Meier survival analysis of BT245-Luc2, showing survival curves and corresponding median survival times (n=8 mice per Mock T cell group and n=8 mice per 10D1-CD99KO-Low CAR T cell group under each experimental condition) and (**F**) Kaplan-Meier survival analysis of SU-DIPGXIII*-Luc2, depicting survival curves and corresponding median survival times (n = 8 mice per Mock T cell group and n = 8 mice per 10D1-CD99KO-Low CAR T cell group under each experimental condition). (**G-I**) Histological assessment of pontine tumors following CAR T-cell therapy. (**G**) Representative H&E and immunohistochemical staining for human CD99 and H3K27M in brain sections from mice treated with the indicated CAR T cells. Scale bar, 50 μm. (**H and** I) Quantification of CD99- and H3K;27M-positive tumor tissue, respectively. Box plots show the median, range, and individual data points (**B and E**). Data are presented as mean ± SEM (**H and I**). Statistical significance was determined using an unpaired Student’s t-test (**B**, **E**, **H**, and **I**) or a log-rank (Mantel-Cox) test (C and F). *\*P < 0.05; ****P < 0.0001*.

10 CAR-positive 10D1-CD99KO-low CAR T cells or an equivalent dose of CD19 CAR T cells (Figure 6, A and D). Despite the lower dose compared with the unedited 10D1 studies in Figure 2, with 10D1-CD99KO-low CAR T cells, a reduction in tumor-associated bioluminescence was observed post-CAR T treatment in both xenograft models. At representative time points during the longitudinal imaging period, day 18, total photon flux was significantly lower in treated mice than in control mice (Figure 6, B and E; Supplemental Figure S10, A, B, D and E). Treated mice survived beyond 250 days without notable weight loss, whereas control-treated animals developed progressive tumors and succumbed to the disease (Figure 6C, F; Supplemental Figure S10C, F).

To assess 10D1-CD99KO-low CAR T persistence, separate cohorts were euthanized approximately 80 days after treatment, beyond the survival time frame of the CD19-treated mice. Human CD45-positive, CAR-positive cells were detected in the spleen and bone marrow and included both CD4-positive and CD8-positive populations (Supplemental Figure S10, G-H). At the endpoint of the study, brains from 10D1-CD99KO-low-CAR T-treated mice lacked histologic evidence of pontine tumors and were negative for H3K27M and human CD99 staining. Control-treated mice retained H3K27M-positive, CD99-positive tumors (Figure 6, G-I). CD99 disruption and enrichment of the CD99-low product therefore converted transient systemic activity into durable tumor control in two K27M-MT DMG models.

### 10D1-CD99KO-low CAR T cells achieve durable tumor control in H3-WT pHGG following systemic and lateral ventricular administration

To determine whether the enhanced therapeutic activity of 10D1-CD99KO-low CAR T cells extended beyond K27M-MT DMG, we next evaluated their efficacy in the H3-WT VUMC-DIPG10-Luc2 orthotopic pontine xenograft model, which had shown limited to no responsiveness to unedited 10D1 CAR T cells. Longitudinal bioluminescence imaging revealed a marked reduction in tumor burden following both routes of administration, as further supported by quantification of total photon flux on day 26, which demonstrated a significant reduction in tumor-associated bioluminescence relative to the corresponding controls. Notably, 10D1-CD99KO-low CAR T cells induced durable antitumor responses following both routes of delivery, tail vein infusion (Figure 7, A-C; Supplementary Figure S11) and lateral ventricle infusion (Figure 7, D-F; Supplementary Figure S12), in contrast to the lack of significant therapeutic benefit observed with unedited 10D1 CAR T cells (Figure 2, G-I). These findings demonstrate that CD99 knockout extends the therapeutic efficacy of 10D1 CAR T cells to H3-WT pHGG despite its relatively lower CD99 expression compared with K27M-MT DMGs.

**Figure 7.**
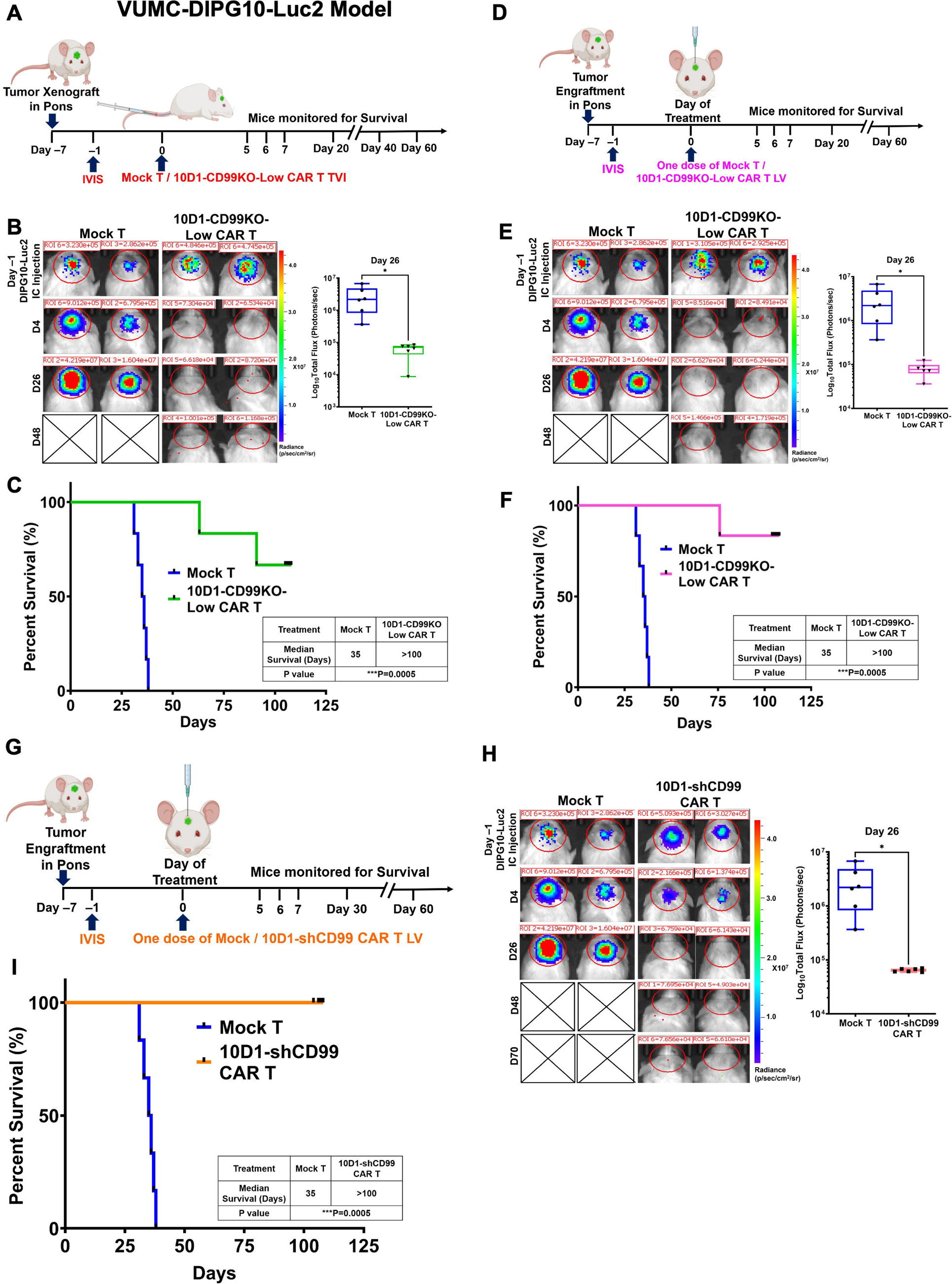
In vivo antitumor efficacy of CD99-directed CAR T cells following CRISPR/Cas9-mediated CD99 disruption or shRNA-mediated CD99 knockdown in H3-WT pHGG. (A-I) Therapeutic evaluation of 10D1-CD99KO-low and 10D1-shCD99 CAR T cells in the VUMC-DIPG10-Luc2 orthotopic pontine xenograft model. (**A, D, and G**) Experimental schematics showing treatment with a single dose of 3 × 10 10D1-CD99KO-low CAR⁺ T cells administered intravenously (**A**), 1 × 10 administered intracerebroventricularly (**D**), or 1 × 10 10D1-shCD99 CAR⁺ T cells administered intracerebroventricularly (**G**), with an equivalent number of mock T cells as controls. (**B**, **E**, and **H**) Representative longitudinal bioluminescence images and quantification of total photon flux on day 26 post-treatment. (**C**) Kaplan-Meier survival analysis of the VUMC-DIPG10-Luc2 mouse model, illustrating survival curves and corresponding median survival times (n = 6 mice per Mock T-cell group and n = 6 mice per 10D1-CD99KO-Low CAR T-cell group under each experimental condition). Data from Figure 2I are overlaid with dotted line for comparison, (**F**) Kaplan-Meier survival curves for the VUMC-DIPG10-Luc2 mouse model, with corresponding median survival times (n=6 mice per Mock T cell group and n = 6 mice per 10D1-CD99KO-Low CAR T cell group for each experimental condition) Data from Figure 2I are overlaid with dotted line for comparison, and (**I**) Kaplan-Meier survival analysis of the VUMC-DIPG10-Luc2 mouse model, showing survival curves and corresponding median survival times (n = 6 mice per Mock T cell group and n = 6 mice per 10D1-shCD99 CAR T cell group under each experimental condition) Data from Figure 2I are overlaid with dotted line for comparison. Box plots show the median, range, and individual data points (**B**, **E**, and **H**). Statistical significance was determined using an unpaired Student’s t-test (**B**, **E**, and **H**) or a log-rank (Mantel-Cox) test (**C, F, and I**). *\*P < 0.05; ***P < 0.001*. *Note: The Mock control group is shared with Supplementary Figure S4A, as these experiments were conducted concurrently*.

Together with the durable responses observed in K27M-MT models, these results support CD99 as a broadly applicable therapeutic target in both K27M-MT DMG and H3-WT pHGG. Importantly, the improved efficacy of 10D1-CD99KO-low CAR T cells in the H3-WT pHGG model suggests that the limited activity of unedited 10D1 CAR T cells may not be attributable solely to differences in tumor antigen expression. Rather, mitigating CAR T-cell fratricide and preserving T-cell fitness may be critical determinants of therapeutic efficacy, enabling durable tumor control even in models with slightly lower CD99 expression relative to K27M-MT DMG.

### Independent genetic suppression of CD99 confirms the therapeutic advantage of 10D1-CD99KO-low CAR T cells

To further validate the therapeutic benefit of reducing CD99 expression independently of CRISPR-mediated gene editing, we employed an shRNA-based knockdown approach. This will allow us to determine whether the enhanced therapeutic efficacy of CRISPR-edited 10D1-CD99KO-low CAR T cells was due to residual CD99 expression rather than its complete elimination. Human donor-matched T cells were transduced with CD99-targeting shRNA, enriched for low CD99 expression, and subsequently engineered to express the 10D1 CAR. Like CRISPR-edited 10D1-CD99KO-low CAR T cells, 10D1-shCD99 CAR T cells exhibited minimal fratricide with greater than 85% viability while retaining potent antitumor activity in vitro in both K27M-MT DMGs and H3-WT pHGGs (Supplementary Figure S13, A-E). Furthermore, we evaluated the efficacy of a single dose of 10D1-shCD99 CAR T cells administered via the lateral ventricle in mice bearing orthotopic VUMC-DIPG10-Luc2 pontine tumors. Longitudinal bioluminescence imaging revealed a reduction in tumor burden following treatment with 10D1-shCD99 CAR T cells, whereas no appreciable antitumor activity was observed in the control groups. These observations were further corroborated by quantitative analysis of total photon flux on day 26 post-treatment, which demonstrated significantly lower bioluminescence signals in 10D1-shCD99 CAR T cell-treated mice relative to controls (Figure 7, G-I; Supplementary Figure S13, F-H).

These findings independently support the therapeutic advantage of reducing CD99 expression and reinforce the rationale for developing 10D1-CD99KO-low CAR T cells as a strategy to overcome fratricide while preserving antitumor efficacy. Given the shared expression of CD99 on normal tissues, we next sought to evaluate the safety implications of this approach and determine the potential for on-target, off-tumor toxicity against normal human cells.

### Assessment of on-target, off-tumor activity of CD99-directed CAR T cells against certain normal human cells

To evaluate potential CAR T toxicity, we assessed CD99 expression and susceptibility to CD99-directed CAR T-cell-mediated killing across different normal human cell types. We examined retinal pigment epithelial (RPE) cells under polarized and unpolarized conditions. CD99 expression was consistently similar between the two conditions. Surface CD99 expression was substantially lower compared to that in K27M-MT SU-DIPG04 tumor cells. (Supplementary Figure S14A). Consistent with their low antigen expression, unpolarized RPE cells were resistant to the 10D1-CD99KO-low CAR T-cell-mediated killing, whereas CD99-high SU-DIPG04 tumor cells were efficiently lysed (Supplementary Figure S14, B-C). Next, in CD99-expressing human T cells (Figure 3G, Supplementary Figure S13A), 10D1-CD99KO-low CAR T cells induced approximately 15-25% greater killing than mock T cells, irrespective of their activation state. Under matched coculture conditions, using CAR T cells derived from the same donor, identical effector and target cell numbers, and parallel assessment of cytokine secretion, the levels of TNF-α, IFN-γ, and IL-2 in response to non-activated and activated T cells were approximately 2.24-, 3.37-, and 18.15-fold lower, respectively, than those elicited by SU-DIPG04 tumor cells (Supplementary Figure S14, D-H). These findings demonstrate a more robust cytokine response to SU-DIPG04 tumor cells than to non-activated or activated T cells under matched coculture conditions.

We further evaluated human umbilical vein endothelial cells (HUVECs). Interestingly, these cells displayed differences in CD99 expression depending on culture conditions. HUVECs maintained as adherent monolayers for three passages exhibited increased surface CD99 expression compared with cells analyzed following short-term suspension culture (Supplementary Figure S14I). In line with these findings, CD99-directed CAR T cells mediated cytotoxicity against short-term HUVEC suspension cultures, although the extent of killing was substantially lower than that observed against those cells grown adherently (Supplementary Figure S14, J-K).

Collectively, these results suggest that susceptibility to CD99-directed CAR T-cell killing may depend on antigen expression levels and cellular context. The variation in CD99 expression observed under different culture conditions further highlights the importance of considering physiological context when interpreting potential CAR T-cell-mediated toxicity from in vitro assays. Notably, despite detectable reactivity against certain CD99-expressing normal cells in vitro, our earlier observations in humanized mice demonstrated no substantial systemic toxicity following clinically relevant lateral ventricle administration of unedited 10D1 CAR T cells. Together, these findings provide encouraging preliminary evidence supporting the safety of CD99-directed CAR T-cell therapy following locoregional administration, while underscoring the need for further evaluation of potential on-target, off-tumor effects in normal human tissues.

## Discussion

The present study identifies CD99 as a promising immunotherapeutic target in both H3K27M-mutant diffuse midline glioma (K27M-MT DMG) and H3-wildtype pediatric high-grade glioma (H3-WT pHGG) and establishes CD99-mediated fratricide as a major determinant of CAR T-cell fitness and therapeutic efficacy. Notably, complete elimination of endogenous CD99 is not necessary to mitigate fratricide, and CAR T cells that retain low levels of CD99 show enhanced antitumor activity, enabling durable tumor control after systemic administration.

Clinical studies of B7-H3- and GD2-directed CAR T cells have established the feasibility of cellular immunotherapy for DIPG and DMG, with encouraging responses in selected patients (11, 35). More recently, the ReMIND phase 1 study has further supported the potential of multi-antigen-directed cellular therapies for pediatric CNS tumors (40). Locoregional CAR T-cell delivery may broaden the repertoire of therapeutically accessible antigens whose expression in peripheral tissues might otherwise limit systemic targeting. In this context, CD99 represents a promising but underexplored therapeutic target, with its expression on effector T cells presenting a distinct engineering challenge.

We previously identified CD99 expression in K27M-MT DMG through cell-surface antigen profiling (13). Our earlier work showed elevated CD99 expression in primary DMG specimens compared with normal brain tissue and established that H3K27M oncohistone contributes to its transcriptional regulation. We also showed that the 10D1 antibody, which recognizes a membrane-proximal CD99 epitope, suppresses tumor growth and enhances the therapeutic activity of radiotherapy, providing a biological rationale for incorporating it into a CAR construct (20). These observations underscore the importance of antigen-binding domain selection in CAR design, consistent with recent studies demonstrating that rational optimization of the binding domain can improve in vivo therapeutic efficacy (41). Although unedited 10D1 CAR T cells exhibited cytotoxic activity against H3-WT cells in vitro, their therapeutic activity in the orthotopic VUMC-DIPG10-Luc2 model was limited. In contrast, 10D1-CD99KO-low CAR T cells induced durable antitumor responses following both systemic and intracerebroventricular administration. These findings suggest that therapeutic efficacy depends not only on tumor antigen density but also on CAR T-cell fitness (42, 43). Although validation in additional H3-WT pHGG models is warranted, these observations broaden the therapeutic rationale for targeting CD99 beyond K27M-MT DMG.

Unedited 10D1 CAR T cells achieved durable tumor control following intracerebroventricular but not systemic administration in K27M-MT DMG models. Relapsed tumors retained CD99 expression, suggesting that antigen loss was not the principal mechanism of treatment failure. Instead, CD99-dependent fratricide and reduced CAR T-cell viability likely contributed to limited systemic efficacy. Although transient pharmacologic inhibition of CAR signaling improved product viability and antitumor activity, as previously demonstrated for CD7-directed CAR T cells (24), this strategy did not prevent relapse. In contrast, CRISPR/Cas9-mediated CD99 disruption enabled durable systemic tumor clearance at substantially lower CAR T-cell doses, with CAR-positive T cells detectable approximately 80 days after treatment. Focal radiotherapy further enhanced the efficacy of unedited 10D1 CAR T cells, consistent with previous studies supporting radiation and CAR T-cell combinations (44, 45). Radiation-induced modulation of CD99 expression and enhanced immune-cell trafficking may contribute and warrant further investigation (20).

Unexpectedly, 10D1-CD99KO-low CAR T cells consistently showed greater expansion, cytokine production, and tumor-cell killing than their CD99-negative counterparts, along with increased expression of NF-κB-regulated and proliferation-associated genes. Although CD99 has established roles in T-cell activation and adhesion (46), recent work by Nam et al. demonstrated that endogenous CD99 deletion did not significantly impair CAR T-cell activation (39). Consistent with this observation, CD19-directed CAR T cells generated from CD99-high, CD99-low, and CD99-negative populations exhibited comparable proliferation and antitumor activity. Together, these findings suggest that the functional advantage associated with residual CD99 expression is context-dependent, although its mechanistic basis remains undefined. Independent shRNA-mediated CD99 suppression further supports partial antigen reduction as an effective strategy for mitigating fratricide while preserving antitumor activity.

CD99 expression on normal hematopoietic, endothelial, and thymic populations represents an important consideration for clinical translation. We observed measurable cytotoxicity against normal human T cells and endothelial cells, whereas retinal pigment epithelial cells with relatively low CD99 expression resisted CAR T-cell-mediated killing. With respect to the T cell-related studies, differential functional reactivity toward malignant and non-malignant cells despite shared target antigen expression was seen, and this has previously been described for CD5-directed CAR T and CAR-NK cells (47, 48). In line with these observations, the attenuated cytokine response observed in cocultures with non-activated and activated T cells relative to SU-DIPG04 tumor cells suggests preferential functional reactivity of CD99-directed CAR T cells toward DMG tumor cells.

Endothelial-cell susceptibility varied with culture conditions, suggesting that antigen density and cellular context influence target-cell recognition (42, 49). Although previous studies using a low-affinity CD99-directed CAR reported minimal toxicity against normal T cells (50), the robust surface expression of the 10D1 CAR and enhanced antitumor activity of the CD99-low product may provide an opportunity to achieve therapeutic efficacy at lower cell doses.

In a humanized mouse model, clinically relevant intracerebroventricular administration of unedited 10D1 CAR T cells reduced tumor burden without significantly depleting circulating or tissue-resident human T-cell populations during the observation period. These findings provide preliminary support for locoregional delivery as a potential clinical strategy for CD99-directed CAR T-cell therapy, although further safety evaluation of the optimized 10D1-CD99KO-low product is warranted. The lack of murine CD99 cross-reactivity of the 10D1 binding domain limits toxicity assessment in conventional xenograft models and the development of a suitable immunocompetent model. Locoregional delivery combined with low initial cell doses, controlled dose escalation, and fractionated administration may help limit systemic exposure while preserving antitumor efficacy. Nevertheless, CD99 expression on vascular endothelial and ependymal cells, together with the potential for systemic trafficking of locally administered CAR T cells, warrants careful evaluation of both local and systemic toxicities. Additional studies in physiologically relevant human systems will be essential to establish the therapeutic window and guide clinical translation (51).

Clinical translation will require scalable and reproducible manufacturing of 10D1-CD99KO-low CAR T cells. Fratricide-resistant CAR T-cell products targeting CD7 and CD5 provide precedents for integrating antigen modulation and gene editing into clinical manufacturing workflows(21, 23, 24, 40). Importantly, residual antigen expression, often considered a limitation of gene editing, may instead confer a functional advantage, potentially improving manufacturing yield and reducing reliance on stringent selection of antigen-negative cells. Although shRNA-mediated knockdown provides an alternative approach, its requirement for an additional lentiviral modification favors optimization of CRISPR-mediated CD99 disruption. Future IND-enabling studies will require scalable enrichment strategies, assessment of donor-to-donor reproducibility, editing efficiency, product potency, genomic safety, and longitudinal persistence (52). Comprehensive off-target editing analyses, matched product comparisons, and longitudinal persistence studies will further inform clinical development.

Collectively, our findings establish CD99 as a promising immunotherapeutic target for K27M-MT DMG and H3-WT pHGG and identify partial suppression of endogenous CD99 as an effective strategy for mitigating fratricide while preserving CAR T-cell fitness. Beyond pediatric gliomas, modulation rather than complete elimination of shared target antigens may represent a broader engineering principle with functional and manufacturing advantages. These findings provide a strong preclinical rationale for advancing CD99-directed cellular therapy toward clinical translation.

## Methods and materials

### Sex as a biological variable

Human T cells from both male and female donors and male and female NSG mice were included in this study. Sex was not evaluated as an independent variable in the statistical analyses. For all NSG or humanized BRGS mouse studies, male and female NSG mice were included.

### Patient tumor tissues and neoplastic cell lines

Tumors were collected at the Children’s Hospital Colorado after obtaining informed consent (IRB protocol 95-500). The clinical and molecular characteristics, sources, and culture conditions of patient-derived K27M-MT DMG and H3-WT pHGG cell lines used in this study are provided in **Supplemental Table S5**.

### Study approval

Human tumor specimens were obtained following informed consent under an institutional review board-approved protocol (IRB 95-500). Human cord blood samples used for the generation of HIS-BRGS mice were obtained under COMIRB protocol 16-0541. All animal studies were conducted under protocols approved by the Institutional Animal Care and Use Committee of the University of Colorado Anschutz Medical Campus.

### Human induced pluripotent stem cell-derived retinal pigmented epithelial cell differentiation and maintenance

The use of human induced pluripotent stem cells (hiPSCs) in this study conformed to the requirements of the University of Colorado Office of Regulatory Compliance. A hiPSC line derived from CD34⁺ cord blood (A18945, Thermo Fisher Scientific) (53) was maintained on vitronectin-coated plates in mTeSR Plus medium (STEMCELL Technologies). RPE differentiation was performed following the triphasic protocol described by Sharma et al.(54), involving sequential retinal induction, retinal pigmented epithelial (RPE) specification, and maturation. At approximately day 40, differentiating RPE cells were enriched by magnetic-activated cell sorting using CD24 and CD56 antibodies. Enriched (or polarized) hiPSC-RPE cells were subsequently maintained on vitronectin-coated surfaces in RPE maturation medium until mature monolayers were established for incubation experiments.

### Human umbilical vein endothelial cell maintenance

Pooled Human umbilical vein endothelial cells (HUVECs) were purchased from Lonza Walkersville Inc. (Catalog # C2519A). Cryopreserved HUVECs were thawed according to the manufacturer’s protocol. For culturing after thawing, cells were maintained under two conditions: 1) the first set of cells was grown as a monolayer, and experiments were done at the 5^th^ passage. 2) In the second set, cells were grown as a suspension using low-attachment plates and experiments were done at passage 1. Both cultures were maintained in Endothelial Cell Growth Medium-2 (EGM-2) supplemented with VEGF, bFGF, EGF, IGF-1, hydrocortisone, and 5% FBS.

### Cell surface antigen screening in DMG

Surface antigen expression in K27M-MT DMG and H3-WT pHGG cells was evaluated using the BioLegend LEGENDScreen Human Phycoerythrin (PE) Kit (Cat# 700007) according to the manufacturer’s instructions. Lyophilized plates were centrifuged (600 g × 5 minutes), reconstituted in 75 µL of deionized water, and stored at 4°C in the dark. Reconstituted antibodies were aliquoted into three 96-well plates (25 µL/well). DMG cells (0.1×10^6^ cells/75 µL cell staining buffer) were added to each well, mixed, and incubated for 1 h at 4°C in the dark. Cells were washed, fixed in 100µL fixation buffer for 10 minutes at room temperature, washed, and resuspended in cell staining buffer (100 µL). 10,000 events per well were collected using a Beckman Coulter CytoFlex S (405/488/561/638 nm lasers) and analyzed in FlowJo. PE channel mean fluorescent intensity (PE-MFI) values for each marker were normalized to plate/antibody-matched IgG controls (15), and normalized PE-MFI for all 355 antibodies was plotted as a heat map in GraphPad Prism (GraphPad Software, Boston, MA; Supplemental Table S1).

### Immunohistochemistry (IHC)

Formalin-fixed, paraffin-embedded tumor cell pellets and mouse brain tissues were sectioned and stained with H&E or human CD99, H3K27M, CD3, CD4, or CD8 antibodies (Supplemental Table S6) at the UCD histology core facility. The mouse brain was sectioned sagittally. Stained slides were scanned at 20X magnification, and images were captured using an Olympus system. Images were quantified using ImageJ.

### CD99 CAR constructs

Variable heavy (V_H_) and light (V_L_) chain sequences were identified from known antibody sequences that bind CD99. The CD99-binding scFv used in this study was derived from previously described anti-CD99 monoclonal antibodies: C7A-CD99 (C7-BBζ, EP2499163B1 and US8710194B2) (34) and 10D1-CD99 (10D1-BBζ, WO2023235767A2) (20). Single-chain variable fragments (scFvs) against CD99 were synthesized by GeneArt (Life Technologies), incorporating a CD8 leader and G4Sx3 linker to the V_H_ and V_L_ sequences. CD99 scFvs were cloned into our modular second-generation CAR transgene within the pLenti lentiviral vector using standard molecular cloning techniques (43, 55). The final CAR transgenes consisted of a CD8 leader, scFv, CD8 hinge-transmembrane domain, 4-1BB signaling domain, and CD3-zeta signaling domain. Final products were confirmed by whole-plasmid nanopore sequencing (PlasmidSaurus) prior to viral production.

### Lentiviral vector production

Lenti-X 293T cells (Takara Bio) were grown to 80-90% confluence and transiently transfected with endotoxin-free Maxipreps (QIAGEN) of CAR-encoding pLenti transfer plasmid and co-plasmids (pMDLg/pRRE, pMD.2G, and pRSV-Rev) using Lipofectamine 3000 (Invitrogen) in Opti-MEM (Thermofisher) per manufacturer’s protocol. Media was replaced 6 h after transfection with OPTIMEM supplemented with FBS (Omega Scientific) and Glutamax (Gibco). Viral supernatant was harvested at 24 h and 52 h post-transfection, pooled, and cleared by centrifugation at 3000 × g for 10 minutes. Supernatant was aliquoted, snap-frozen on dry ice, and stored at -80°C.

### Transduction of primary T cells

Primary human T cells were isolated from leukocyte traps from de-identified, healthy platelet donors from the Children’s Hospital Colorado blood bank by Ficoll gradient separation (Sigma-Aldrich), followed by magnetic negative selection using EasySep Human T cell Isolation Kit (Stem Cell Technology), and were cryopreserved as previously described (43, 55). Cryopreserved human T cells were thawed at 2×10 cells/mL and activated with a 3:1 ratio of Human T-expansion and activation CD3/CD28 beads (Catalog #11132D, Thermo Fisher Scientific) to T cells in AIM-V medium supplemented with 5% heat-inactivated FBS, 5 mL GlutaMax (Invitrogen), 10mM HEPES (Invitrogen), and 40IU/mL IL-2 (R&D Systems). Two days later, 2×10 activated T cells were plated in 0.5 mL of medium with 3mL of corresponding lentiviral supernatant, protamine sulfate (10 µg/mL), and hIL-2 (40 IU/mL) in 6-well plates. Plates were spun at 1000g for 2 h at 32°C, then returned to a 37°C incubator with 10% CO2. The following day, Dynabeads were magnetically removed, and transduced T cells were re-suspended at 0.5×10 per mL and expanded in vitro in 100 IU/mL hIL-2 for 4 days. Transduction efficiency was evaluated by flow cytometry prior to cryopreservation and/or experiments. Mock T and CD19 CAR T cells were generated using the corresponding control vectors under equivalent culture conditions.

### Human non-activated and activated T cells

Donor-matched human T cells, both non-activated and activated, were generated using CD3/CD28 beads, respectively, and cultured for 3 days using the aforementioned T cell culture procedure. These cells were subsequently used in the CAR T coculture experiments described in the following sections.

### Flow cytometry

#### CD99 expression

A single-cell suspension of tumor cells, human normal cells including T cells, hiPSC-RPE and HUVEC cells was incubated with either control IgG or a CD99 antibody for 30min at 4°C, washed, and analyzed by flow cytometry. Flow cytometry was additionally used to assess residual CD99 expression following CRISPR/Cas9-mediated disruption, characterize 10D1-CD99KO-low and 10D1-CD99KO-neg T-cell populations, and assess shRNA-mediated knockdown. Antibody details and dilutions are provided in Supplemental Table S6.

#### CAR T cell transduction

100,000 cells were added to four wells each for CD99 CAR T cells and control, mock T or CD19 CAR T cells were plated in round-bottom 96-well plates at 100,000 cells/well, washed twice with staining buffer (BioLegend) and stained for 30 minutes at 4°C with: CD99Fc (1:33, R&D systems), anti-G4S antibody (1:100, Cell Signaling Technologies), Isotype control, or were left unstained. Cells were washed twice with 200µL of cell staining buffer. Cells incubated with CD99Fc were stained with PE-labeled Gl F(ab’)2 Anti-Human IgG (y) (1:100, Invitrogen) for 30 minutes at 4°C and washed twice. Cells were resuspended in 100 µL of cell staining buffer with DAPI (1:1000, Millipore Sigma) and run on a CytoFLEX LX cytometer (Beckman Coulter), and CAR receptor expression was quantified using FlowJo.

### Pharmacological inhibition of transient CAR signaling in 10D1 CAR T

Transient pharmacological inhibition (PI) of CAR signaling during T-cell manufacturing was performed as previously described (24). On day 0, healthy donor T cells were thawed, transferred into warm TCEM, counted, and pelleted. Cells were resuspended in TCEM at 2×10 cells/mL with 100IU/mL hIL-2, and 200nM Ibrutinib (Catalog# S2680; Selleckchem) was added. Dynabeads were then added at a 3:1 bead-to-cell ratio. On day 2, cells were transduced with 10D1 viral supernatant, and 200nM Dasatinib (Catalog# S1021; Selleckchem) was added post-transduction. Transduced T cells were expanded in the TCEM media containing 200nM of Ibrutinib and Dasatinib for a further 6 days. PI-inhibited 10D1 (10D1 PI) CAR T-cell viability was assessed by counting, and CAR T efficiency was assessed by flow cytometry. The timing of drug withdrawal and subsequent use for in vitro and in vivo studies is given in Figure 4A.

### CRISPR/Cas9 gene editing in human T cells

Synthetic guideRNA (sgRNA) targeting CD99 (Hs.Cas9.CD99.1.AB, Integrated DNA Technologies) and Alt R Cas9 nuclease were combined to form ribonucleoprotein (RNP) complexes. Human T cells were harvested on day 3 post-activation, debeaded, washed in PBS (∼10×10 cells), and resuspended in 240 µL of P3 Primary Cell Solution (Lonza) with 15 µL of Alt R Cas9 Electroporation Enhancer (Catalog#1075915, Integrated DNA Technologies) and 90 µL of the RNP mixture. The final mixture was transferred to a cuvette and nucleofected using the Amaxa 4D Nucleofector X Unit with the P3 Primary Cell 4D Nucleofector X Kit L (Catalog# V4XP 3012, Lonza).

Following electroporation, two strategies were used to transduce T cells with a CD99 CAR. *Strategy 1*: Electroporated T cells were incubated for 24 h in TCEM media with 100 IU/ml hIL-2, and CD99-negative cells were isolated by flow sorting (Astros EQ, Beckman Coulter) at the UC AMC Flow Cytometry Core. Cells were flow-sorted using the CD99 antibody (Catalog# 371308, BioLegend). CD99-negative T cells were transduced with a 10D1 CAR or with a control viral supernatant and cultured as described above.

#### Strategy 2

Unseparated, electroporated T cells were transduced with 10D1 CAR viral supernatant and expanded for four days in the presence of hIL-2 (100 IU/mL). CD99-negative and CD99-low gates were identified by staining for CD99 (Catalog# 371308, BioLegend) and sorting on an AstroEQ (Beckman Coulter). 10D1-CD99KO-neg and 10D1-CD99KO-low CAR T cells were expanded and used in downstream experiments.

We assessed residual surface CD99 expression by flow cytometry following gene editing and CAR transduction. Edited CAR T cells were classified as CD99-negative or CD99-low based on surface CD99 expression relative to unedited T cells. We evaluated the resulting populations for viability, expansion, CAR expression, cytokine production, and cytotoxicity.

### shRNA-mediated CD99 knockdown in CAR T cells

Human T cells were transduced with a lentiviral shRNA construct targeting CD99. Plasmids were purchased from the Functional Genomics Core at the University of Colorado AMC (shCD99, *TRCN0000057503*), enriched for low surface CD99 expression by flow cytometry sorting, and subsequently transduced with the 10D1 CAR. CD99 expression and CAR transduction efficiency were assessed by flow cytometry. The resulting 10D1-shCD99 CAR T cells were evaluated for viability, antitumor activity in vitro, and therapeutic efficacy following lateral ventricular administration in orthotopic pontine glioma xenografts.

### Bulk RNA sequencing

Human donor T cells, transduced with either mock vector or the 10D1 CAR construct, were cocultured with BT245-Luc2 cells for 24 hours. Following coculture, CAR T cells were isolated using anti-CD45 microbeads (Catalog# 130-045-801, Miltenyi Biotec). Cells were washed with 1X PBS, and total RNA was extracted from mock- and 10D1 CAR T cells using the miRNeasy Mini Kit (Qiagen, Cat. No. 217084) with QIAzol Lysis Reagent according to the manufacturer’s instructions. RNA library preparation and sequencing were performed by Novogene Corporation Inc. (Sacramento, CA, USA). Transcriptome sequencing was conducted on an Illumina NovaSeq 6000 platform using a paired-end 150-bp sequencing strategy. Sequence quality was assessed using FastQC (56), and adapter sequences and low-quality bases were removed using Trim Galore (57). Cleaned reads were aligned to the human reference genome (GRCh38) using STAR (58), and gene-level read counts were generated with featureCounts (59) based on GENCODE gene annotations. The resulting count matrix was imported into R for normalization and differential gene expression analysis using DESeq2 (60) or edgeR (61). When necessary, batch effects were corrected using the SVA package (62). Data quality was evaluated by principal component analysis (PCA) and hierarchical clustering. Gene expression patterns and differential expression results were visualized using ggplot2 (63), pheatmap (64), and ComplexHeatmap (64). Differentially expressed genes were subjected to pathway enrichment analysis using clusterProfiler (65) and fgsea (66), with gene sets obtained from the Molecular Signatures Database (MSigDB)(67). All analyses were conducted within a reproducible R/Bioconductor framework using version-controlled scripts.

### Single-Cell Transcriptome RNA Sequencing (scRNA-seq)

As described in Strategy 2 under CRISPR/Cas9 gene editing in human T cells, the nucleofected T cell population was first transduced with the 10D1 CAR viral supernatant and subsequently expanded for 4 days. On day 5 post-transduction, live singlet T cells were gated and flow-sorted based on CD99 expression using an anti-CD99 antibody (Catalog #371308, BioLegend). Viable CAR-positive unedited 10D1 CAR T cells, as well as CRISPR-edited 10D1 CAR T cells within the CD99-negative and CD99-low gates, were isolated. Cells were washed twice with PBS before scRNA-seq. For scRNA-seq, the sequencing library was prepared using a Chromium Controller with the Chromium Single Cell V3 Chemistry Library Kits: Gel Bead & Multiplex Kit and Chip Kit (10X Genomics). Samples were sequenced on a HiSeq 2500 or NovaSeq 6000 (Illumina) to achieve approximately 50,000 reads per cell (a total of 5000 cells per cell line). Raw FASTQ sequencing reads were processed with CellRanger (10X Genomics). The CellRanger output count data were analyzed using the Seurat v5.0 package.

Briefly, samples were filtered for cell- and gene-level integrity. Systematic bias and batch effects were evaluated using sample metadata and cell-cycle information. Samples were normalized using the SCTransform function, followed by principal component (PC) selection. The number of PCs used was applied to identify cell clusters. Cell-type annotation within clusters was performed using the SingleR R package (68). Differential gene expression analysis for each cluster was conducted with the FindMarkers function. Pseudo-time analysis was performed using the slingshot R package (69). Finally, cellular crosstalk was examined to identify receptor: ligand signaling between cells using CellChatDB (70). The data were visualized as a heat map illustrating gene expression changes associated with T cell apoptosis, exhaustion, and proliferation.

### Gene-edited CAR T cells and Viability testing

After performing the CRISPR/Cas9-mediated CD99 knockout described in Strategy 1, we sorted the cells on the AstrosEQ (Beckman Coulter flow sorter) at the UC AMC Flow Cytometry Core. Cells were sorted using the CD99 antibody (BioLegend, Catalog# 371308). These cells were sorted into CD99-low and CD99-negative T cell populations using the gating strategy in Supplementary Figure S9A. The sorted T cell populations were then transduced with either 10D1 CAR or CD19 CAR (FMC63 scFv). Transduced cells were seeded in a separate 96-well plate (50,000 cells) in triplicate, and changes in viability were measured at 0, 24, 48, and 72 h using the CellTiter-Glo® Luminescent Cell Viability assay (Promega, Catalog# G7572). The data were then normalized to the 0-hour time point.

## Functional Assays

### Control CAR-T cells

To account for donor-to-donor variability, experiments used CAR T cells generated from multiple healthy donors. Because brain tumor cells lack CD19 expression, mock T cells or CD19 CAR T cells were included as controls to distinguish nonspecific T cell activation from true antigen-specific CAR activity.

### xCELLigence-based cytotoxicity assay

Tumor cell killing was quantified using the real-time xCELLigence impedance assay. Target cells (2000 to 10,000 cells) were seeded onto E-96 plates in 100 μL of respective tumor cell media (Supplemental Table S5) and cultured for 24 hours or until they reached logarithmic growth phase. At that point, CAR T cells in 100 µL of T-cell culture medium (TCEM) were added at the indicated effector-to-target ratio. Changes in impedance-derived cell index were monitored continuously as a readout of tumor cell cytolysis. Similar experiments were performed with the normal HUVEC cells and hiPSC-RPE cells.

#### Luminescence-based analysis of cytotoxicity and tumor rechallenge response of CAR T cells

i. To assess the cytotoxic function of the generated CAR T cells, these cells were cocultured with luciferase reporter-expressing DMG tumor cells at different E:T ratios. After 24 hours of coculture in a non-transparent white 96-well plate, the number of tumor cells killed was measured by the reporter cells’ luminescence. The percentage of tumor cell killing was calculated by normalizing the luminescence signal to that of wells containing only luciferase reporter cells.
ii. Repeated stimulation of CAR T cells with luciferase-expressing K27M-MT DMG and H3-WT pHGG tumor cells was performed using 10D1 and 10D1-PI CAR T cells to investigate the effect of fratricide inhibition on tumor cell killing. 10,000 tumor cells were added every 24 hours to wells containing either 2500, 5000, or 10,000 CAR-positive T cells. In parallel, mock T cells were dosed similarly. The percentage of tumor cells remaining 24 hours after each addition was calculated using the same luminescence assay method described above for cytotoxicity assessment.

#### Flow cytometric evaluation of cell killing

For the flow cytometry assay, after coculture with CAR T cells, normal human cells were stained with their relevant antibodies (Supplemental Table S6). HUVECs were stained for specific CD31 (PECAM-1), while non-activated and activated T cells were stained with cell-permeant Calcein AM (CAM; Live Technologies, Catalog # C1430; final concentration: 10 µM in flow buffer). CAR T cells were stained for CD45 and G4S when cocultured with HUVECs and non-activated and activated T cells, respectively. Percent cell killing was assessed by gating on CD45^-^CD31^+^DAPI^+^ for HUVECs and G4S^-^CAM^+^DAPI^+^ for T cells and represented as histograms.

#### Cytokine analysis

At different E:T ratios, CAR T activation was assessed by measuring human IL-2, IFN-γ, and TNF-α levels in 24-hour coculture supernatants using DuoSet ELISA kits (TNF-α: Catalog # DY210, IFN-γ: Catalog # DY285B, and IL-2: Catalog # DY202; R&D Systems), following the manufacturer’s recommended protocols. Similar experimental assays were performed to test CAR T cell activation against normal T cells.

### In vivo pontine glioma xenograft establishment and treatments

#### Pontine tumor establishment

We have successfully generated orthotopic glioma xenografts in NSG mice under approved IACUC protocols (20, 71, 72). K27M-MT DMG (HSJD-DIPG007-Luc2-GFP, BT245-Luc2-GFP and SU-DIPGXIII*-Luc2-GFP) and H3-WT pHGG (VUMC-DIPG10-Luc2-GFP) cell lines or primary tumor cells by intracranial transplantation into the pons. The tumors were allowed to grow to a size corresponding to approximately 10-10 photons/sec, as measured by bioluminescence imaging (BLI). Once tumors were established in the pons, mice received a single dose of the indicated CAR T cells via the delivery route and at the cell dose specified in the CAR T treatment section.

#### CAR T treatment

##### Intravenous delivery of CAR T

Freshly generated or thawed CAR T cells were counted; CAR expression was determined by flow cytometry, and the cells were infused into mice. For 10D1 CAR T, 15 million CAR-positive T cells were infused with an equivalent number of mock T cells. For 10D1-PI CAR T and 10D1-CD99KO-low CAR T, a single dose of 10 million and 3 million CAR-positive cells, respectively, was infused with equivalent numbers of CAR-positive CD19 CAR T or mock control T cells.

##### Lateral ventricular delivery of CAR T

In K27M-MT DMG and H3-WT pHGG pontine xenograft models, a single dose of 3 million CAR-positive T cells was administered intracerebroventricularly (ICV) into the lateral ventricle (LV). In addition to unedited 10D1 CAR T cells, the therapeutic efficacy of 10D1-CD99KO-low CAR T cells was evaluated in the VUMC-DIPG10-Luc2-GFP model. The in vivo efficacy of 10D1-shCD99 CAR T cells was also evaluated following LV administration in orthotopic pontine glioma xenografts established using VUMC-DIPG10-Luc2-GFP. An equivalent number of control mock T or CD19 CAR T cells was used.

##### Radiation in combination with CAR T

To determine the effect of 10D1 CAR T in combination with radiation therapy (RT) on tumor growth in vivo, the orthotopic BT245-Luc2-GFP model was established in the pons of mice. Mice were randomized into two treatment groups: (i) RT (3 Gy) + CD19 CAR T and (ii) RT (3 Gy) + 10D1 CAR T. Image-guided irradiation was delivered using an X-RAD SmART small animal irradiator (Precision X-Ray) with a 225 kVp, 20 mA beam and a 6.01-Gy/minute dose rate. During irradiation, mice were anesthetized and placed prone on the irradiator bed, with their nose in a nosecone delivering in-machine anesthesia. Fluoroscopy was used to center the pons at the isocenter in two orthogonal planes. Half of the prescribed dose per fraction was delivered to each side of the head to create a more uniform dose distribution, which was confirmed by a Monte Carlo simulation using SmART-Advanced Treatment Planning software (SmART Scientific Solutions). These results have been presented alongside those from the treatment of unirradiated mice with the same CAR T in Supplemental Figure S5.

##### In vivo treatment analysis

Mice were monitored for changes in tumor flux, survival, and GvHD. Changes in tumor burden were measured by BLI flux, and mouse survival was evaluated to assess the effect of CD99-based CAR T cells in animal models of K27M-MT DMG and H3-WT pHGG. Mice were monitored for weight loss and neurologic symptoms such as ataxia and lethargy. Mice receiving CAR T cell treatment were monitored longitudinally for the development of graft-versus-host disease (GvHD), including changes in body weight, posture, activity level, fur texture, skin integrity, and the presence of diarrhea. Body weight was measured once every week until they reached the endpoint. Mice were euthanized at the endpoint defined by the approved IACUC protocol, and survival was tracked. Mice that succumbed to tumor progression were evaluated for the presence of tumor in the brain by IHC.

##### Testing *in vivo* persistence of CAR T cells

A cohort of mice treated with the 10D1-CD99KO-low CAR T cells was euthanized ∼80 days after CAR T infusion to harvest spleen and bone marrow. Single-cell suspensions of spleen and bone marrow were obtained by gently grinding the tissue and filtering through a 100µm cell strainer. Human T cells were identified using antibodies against human CD45, CD8, and CD4, and the surface expression of the CAR was assessed using the CD99Fc antibody (Catalog# 3968-CD, R&D Systems). Flow cytometry was performed on the CytoFlex LX flow cytometer, and data were analyzed using FlowJo.

### Generation and treatment of humanized HIS-BRGS mice

Humanized BALB/c-BALB/c-Rag2^null^Il2rg^null^Sirpa^NOD^ (BRGS) mice were generated as previously described (36, 73, 74). Briefly, neonatal BRGS mice received 300 rad irradiation followed approximately 4 hours later by transplantation of 0.3-0.7 × 10 ex vivo-expanded human cord blood-derived CD34⁺ hematopoietic stem cells obtained under COMIRB protocol 16-0541. Human immune reconstitution was assessed by peripheral blood flow cytometry at 10 and 14 weeks after engraftment.

Five HIS-BRGS mice were generated 5 weeks before the experimental cohort to produce cord blood-matched CAR T cells. At 26 weeks of age, lymph nodes and spleens were harvested, and human T cells were isolated by negative selection (Miltenyi Biotec) following depletion of murine cells using anti-mouse Fc receptor (clone 2.4G2) and biotinylated anti-mouse CD45 antibodies. Splenocytes underwent an additional plastic adherence step to remove murine monocytes. Mock T and 10D1 CAR T cells were generated as described above.

A second cohort of 14 cord blood-matched HIS-BRGS mice was selected with similar chimerism. These mice were implanted with luciferase-expressing BT245-Luc2-GFP cells at 21 weeks of age. Mice were allocated to treatment groups based on comparable human chimerism and tumor burden and received intra- or lateral ventricular administration of 3 × 10 mock T or 10D1 CAR T cells. Tumor burden was monitored by bioluminescence imaging, and peripheral blood was collected 5 days after treatment for immune profiling. To minimize the influence of temporal changes in human immune chimerism and enable comparable assessment of immune-cell populations across treatment groups, mice were euthanized at a predetermined study endpoint. Blood, lymph nodes, spleens, and brain tumors were collected for flow cytometric analysis (Supplemental Figure S6).

### Flow cytometric analysis of HIS-BRGS tissues

We prepared single-cell suspensions from lymph nodes and spleens by mechanical dissociation and from brain tumors using the gentleMACS dissociation system (Miltenyi Biotec), as previously described (2). Human immune reconstitution and T-cell populations were assessed using fluorochrome-conjugated antibodies against mouse CD45 and human CD45, CD3, CD4, CD8, B cell (CD19, HIB19), myeloid cell (CD11b-ICRF44 and CD14-63D3), and CD99 (3B2/TA8), as applicable. Human T-cell frequencies and CD99 expression were evaluated in peripheral blood and harvested tissues to assess the potential on-target, off-tumor effects of CD99-directed CAR T-cell therapy. Antibody details are provided in Supplemental Table S6.

## Statistical analysis

In vitro experiments included at least three independent replicates unless otherwise indicated. Statistical significance was assessed using Student’s t-test or ANOVA with appropriate multiple-comparison corrections, as specified in the figure legends. Survival was analyzed using Kaplan-Meier estimates and the log-rank (Mantel-Cox) test. Data are presented as mean ± SEM unless otherwise indicated. Sample sizes, biological replicates, donor numbers, statistical tests, and definitions of error bars are provided in the corresponding figure legends. *P < 0.05* was considered statistically significant. We performed statistical analyses using GraphPad Prism. Individual figure legends display the corresponding P values. Throughout the study, *P < 0.05 (*), P < 0.01 (**), P < 0.001 (***), and P < 0.0001 (****)* were considered significant, while P > 0.05 was deemed non-significant (ns).

## Data Availability

The datasets generated during this study have been deposited in the NCBI Gene Expression Omnibus (GEO). The scRNA-seq dataset is available under accession number **GSE336326**, and the bulk RNA-seq dataset is available under accession number **GSE336328**.

## Supporting information

Supplemental Figures with Legends

## Acknowledgments

The authors gratefully acknowledge the UC AMC Tissue Histology Shared Resource, Genomics Core, and Small Animal Irradiator Shared Resource for their technical support and contributions to this study. These resources were supported in part by the Cancer Center Support Grant (P30CA046934), the NIH High-End Shared Instrumentation Grant (S10OD023485), and the NIH SIFAR Shared Instrumentation Grant (S10OD027023). The authors extend their appreciation to Elizabeth E. Smith for her assistance with immunohistochemical (IHC) staining. The authors also acknowledge the Pathology Shared Resource and the Molecular Biology Core Facility at the UC Barbara Davis Center for Diabetes for providing mycoplasma testing and cell line fingerprinting services. This research utilized the Colorado Animal Imaging Shared Resource (RRID: SCR_021980), supported by the University of Colorado Cancer Center Support Grant (NCI P30CA046934) and the NIH SIFAR Shared Instrumentation Grant (S10OD027023). Additional support was provided by the University of Colorado Cancer Center Bioinformatics and Biostatistics Shared Resource (NIH/NCI P30CA046934). This study also utilized the Preclinical Human Immune System Mouse Models (PHISM) Shared Resource (RRID: SCR_021990), supported in part by the NIH Cancer Center Support Grant (P30CA046934). The authors thank Dr. Christopher Ng, Ms. Allaura Cox, and Mr. Adrian Chan for their advice and assistance with the procurement, culture, and maintenance of HUVECs. Animal illustrations in experimental protocols and CAR T cell schematics were created using BioRender. S.V. extends special thanks to Dr. Terry Fry for his invaluable guidance and support. S.V. received support from the Morgan Adams Foundation, the Cancer League of Colorado, Laya Arts Academy, Department of Defense, Cure Starts Now, SPARK-CU, and the Peter Barton Foundation. Additional grant funding was obtained through collaborations with M.E.K., including support from the ChadTough Foundation (S.V., PI; M.E.K., Co-I), the Cancer League of Colorado (Co-PIs), Golfers Against Cancer (S.V., PI; M.E.K., Co-I), and the St. Baldrick’s Foundation (S.V., PI; M.E.K., Co-I). Funding shared with R.V. included SPARK-REACH and CHADTough new investigator funding (S.V., PI; R.V., Co-I). M.E.K. received support from NIH/NCI Paul Calabresi Career Development Award K12CA086913-18, NIH/NCI R01-CA260909, and NIH/NCI R01-CA269269, CureSearch Foundation Young Investigator International Award in Pediatric Cancer Drug Development, SebastianStrong Foundation, Leukemia & Lymphoma Society SCOR grant 7033-24, and the V Foundation for Cancer Research T2024-025.

## Author Contributions

I.B. conducted various in vitro and in vivo experiments. K.M. performed most of the in vitro flow cytometry experiments to assess CAR expression and CAR T-cell persistence, in vitro cytokine testing and analyses, luciferase assays, xCELLigence assays, and immunohistochemistry analyses; he also helped create publication-quality Figure for the manuscript. L.L. cloned all the CAR T-cell constructs used in this study. S.L.C. performed BioLegend cell-surface marker screening. A.M.P., B.B., and D.Z. carried out the in vivo tumor implantations and intracerebroventricular injections. J.O. assisted with preparing CAR lentiviral supernatant and performed flow cytometry to assess CAR expression. D.Z., B.S., and T.P. analyzed both bulk and single-cell RNA-seq datasets. J.M. performed flow cytometry to evaluate CAR expression.

H.C. and C.C. helped with the in vitro cytokine assay. D.B. and M.F.G. maintained and provided experimental advice on hiPSC-RPE cells. J.L. performed all the humanized mouse-related studies, including flow cytometry. R.V. supported the overall project idea, is the IP holder of the 10D1 antibody and scFv (along with S.V.), and assisted with manuscript editing.

M.E.K. and S.V. conceived and designed the project and helped troubleshoot experimental issues. S.V. led the study by conducting additional in vitro experiments, designing xenograft studies, performing CRISPR gene editing, and drafting the manuscript; M.E.K. participated in manuscript editing.

