## Supplemental Figures with Legends for "Fratricide-resistant CD99-directed CAR T cells for diffuse midline glioma and H3-wildtype pontine high-grade glioma"

### Supplemental Figure S1:

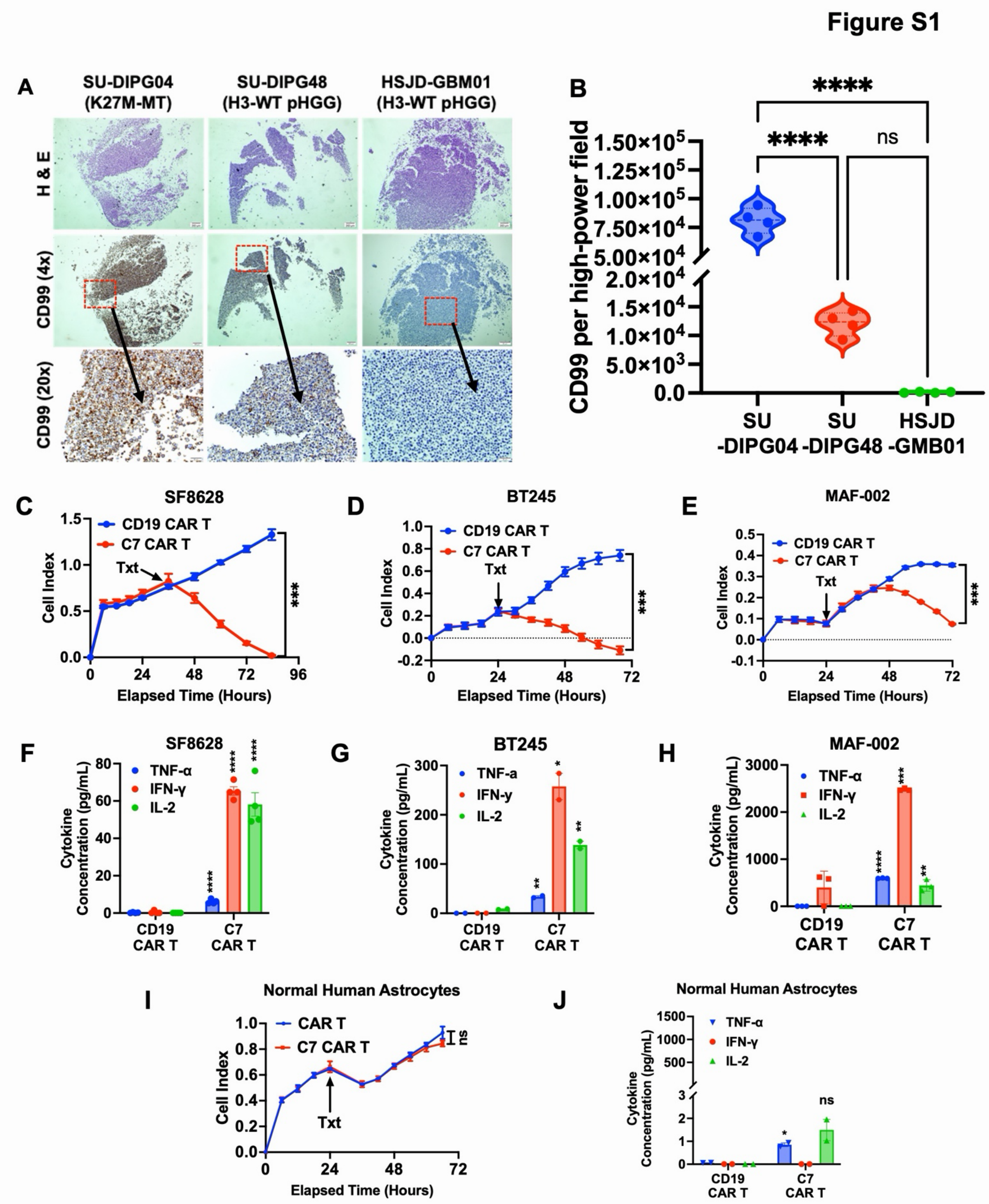

**Figure S1: CD99 expression in H3K27M-mutant (K27M-MT) diffuse midline glioma (DMG) and H3-WT pediatric high-grade glioma (H3-WT pHGG) models and selective cytotoxicity of C7 CD99-directed CAR T cells against pons pontine DMG cells with minimal reactivity toward normal human astrocytes (NHA) (A)** Representative immunohistochemical (IHC) staining of CD99 in SU-DIPG04 (K27M-MT DMG), SU-DIPG48 (H3-WT pHGG), and HSJD-GBM01 (H3-WT pediatric GBM) xenografts. The regions outlined by red dotted boxes in the 4× images are shown at higher magnification (20×) in the corresponding images below. Tumor regions are identified using H&E staining, as shown in the top panel. **(B**) Quantification of CD99 immunoreactivity in the HSJD-GBM01, SU-DIPG48 and SU-DIPG04 xenografts. High CD99 expression in the K27M-MT compared with H3-WT cell lines. **(C-E) Real-time** xCELLigence analysis of K27M-MT DMG cell lysis following treatment with C7 CAR T cells. **(F-H) Quantification of** cytokines: analysis of TNF, IFN, and IL-2 secretion when K27M-MT DMG cells were co-cultured with mock and C7 CAR T cells. (I–J) C7 CAR T cells exhibited no significant cytotoxicity against normal human astrocytes (NHA), as assessed by xCELLigence (I), and induced minimal cytokine secretion (TNF-α, IFN-γ, and IL-2) compared with control CD19 CAR T cells (J). Data are presented as mean ± SEM. Data are presented as mean ± SEM. Functional assays were performed at an effector-to-target (E: T) ratio of 1:1 using matched donors. *In vitro* cytokine secretion and cytotoxicity assays were performed with at least three ($n \geq 3$) and four ($n \geq 4$) technical replicates, respectively. Statistical significance was determined using an unpaired Student’s *t*-test or two-way ANOVA with the Geisser–Greenhouse correction, as appropriate. $*P < 0.05$; $**P < 0.01$; $***P < 0.001$; $****P < 0.0001$.

### Supplemental Figure S2:

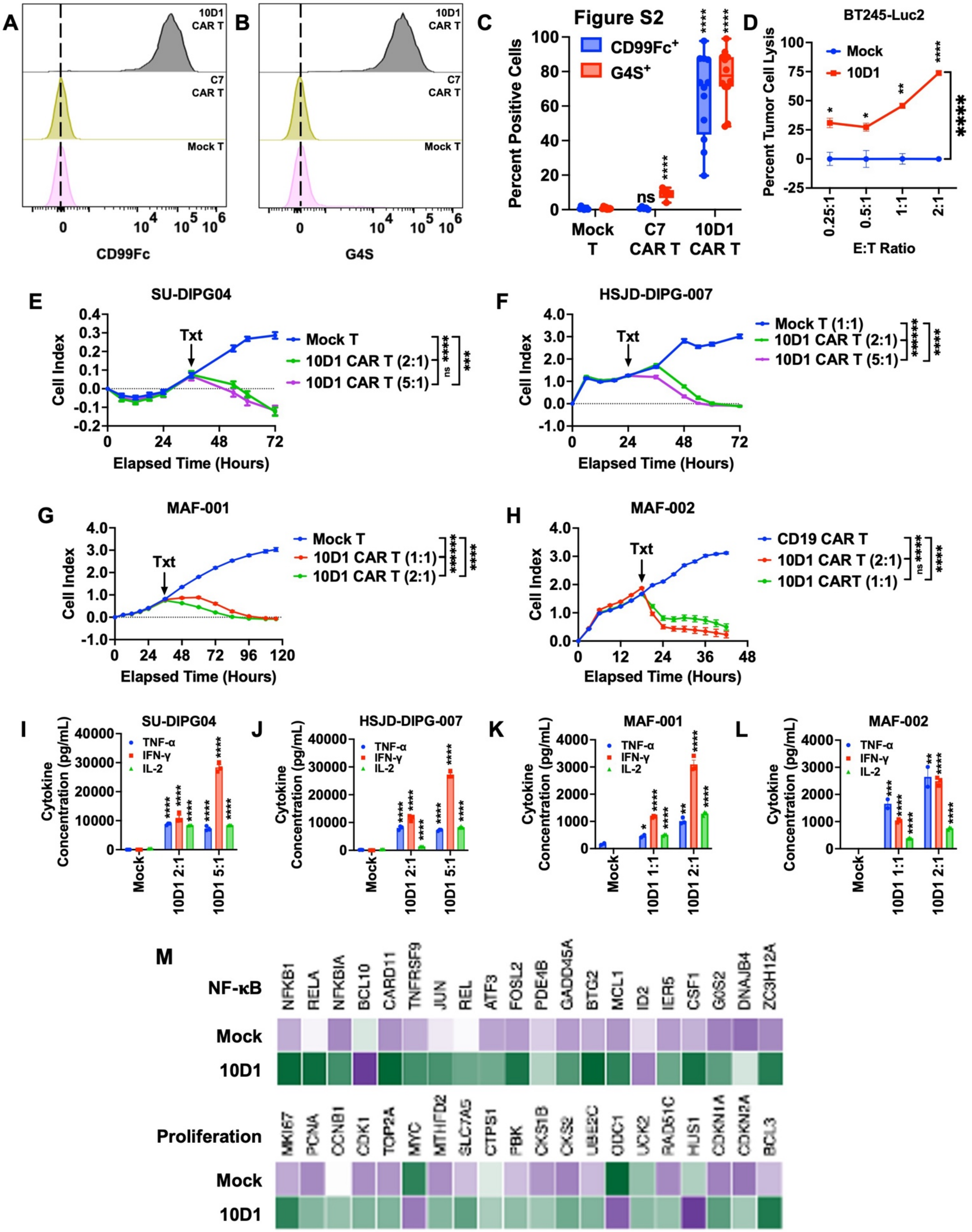


M: Mock T co-cultured with BT245 cells for 24 hours
10D1: 10D1 CAR T co-cultured with BT245 cells for 24 hours

**Figure S2**: **Cell surface expression of the 10D1 CAR and functional characterization of 10D1 CAR T cells across K27M-mutant DMG cell lines and short-term patient-derived cultures.** (**A-B**) Flow cytometric analysis of CAR surface expression using CD99Fc recombinant antibody (**A**) and G4S-specific staining (**B**) in 10D1 CAR T cells compared with C7 CAR T and mock T cells. **(C**) Percentages of $CD99Fc^+$ and $G4S^+$ cells in mock, C7, and 10D1 CAR T cells generated from multiple healthy donors, as determined by flow cytometry following transduction. Sample sizes included n = 3 for mock and C7 CAR T cells, and n = 12 for 10D1 CAR T cells. Data are shown as boxplots with medians (horizontal lines), ranges from minimum to maximum (box boundaries), and individual donor values (dots). (**D**) Percent tumor lysis determined by a luciferase-based cytotoxicity assay following 24 h of co-culture of BT245-Luc2 cells with 10D1 CAR T cells at the indicated effector-to-target (E:T) ratios. (E–H) Real-time xCELLigence analysis of K27M-MT DMG cell lysis across established cell lines and short-term patient-derived cultures. **(E-H**) xCELLigence assay measuring K27M-MT DMG cell lysis (**E**) SU-DIPG04, (**F**) HSJD-DIPG007, (**G**) MAF-001, (H) MAF002 lines over time following treatment with mock and 10D1-indicated CAR T cells. (**I-L**) Quantification of TNF-α, IFN-γ, and IL-2 secretion following co-culture of 10D1 CAR T cells or mock T cells with H3 K27M-mutant DMG cells,(**I**) SU-DIPG04, (**J**) HSJD-DIPG-007, (**K**) MAF-001, and (**L**) MAF-002 cells, at the indicated E: T ratios compared to control mock T. Cells were treated with different effector-to-tumor ratios as shown in the figures. (**M**) Bulk RNA-seq analysis of mock T and 10D1 CAR T cells following 24 h of co-culture with BT245-Luc2 cells. T cells were isolated using human CD45-specific magnetic beads. Heatmaps depicting enrichment of NF-κB-related and proliferation-associated transcriptional programs are shown**.** See **Supplemental Table S2** for the whole data set. Unless otherwise indicated, data are presented as mean ± SEM. Functional characterization was performed at indicated E: T ratios using donor-matched T cells. *In vitro* cytokine assays and cell-killing assays were performed with at least three ($n \geq 3$) and four ($n \geq 4$) technical replicates, respectively. Statistical significance was determined using an unpaired Student’s *t*-test or two-way ANOVA with the Geisser–Greenhouse correction, as appropriate. $*P < 0.05$; $**P < 0.01$; $***P < 0.001$; $****P < 0.0001$.

### Supplemental Figure S3:

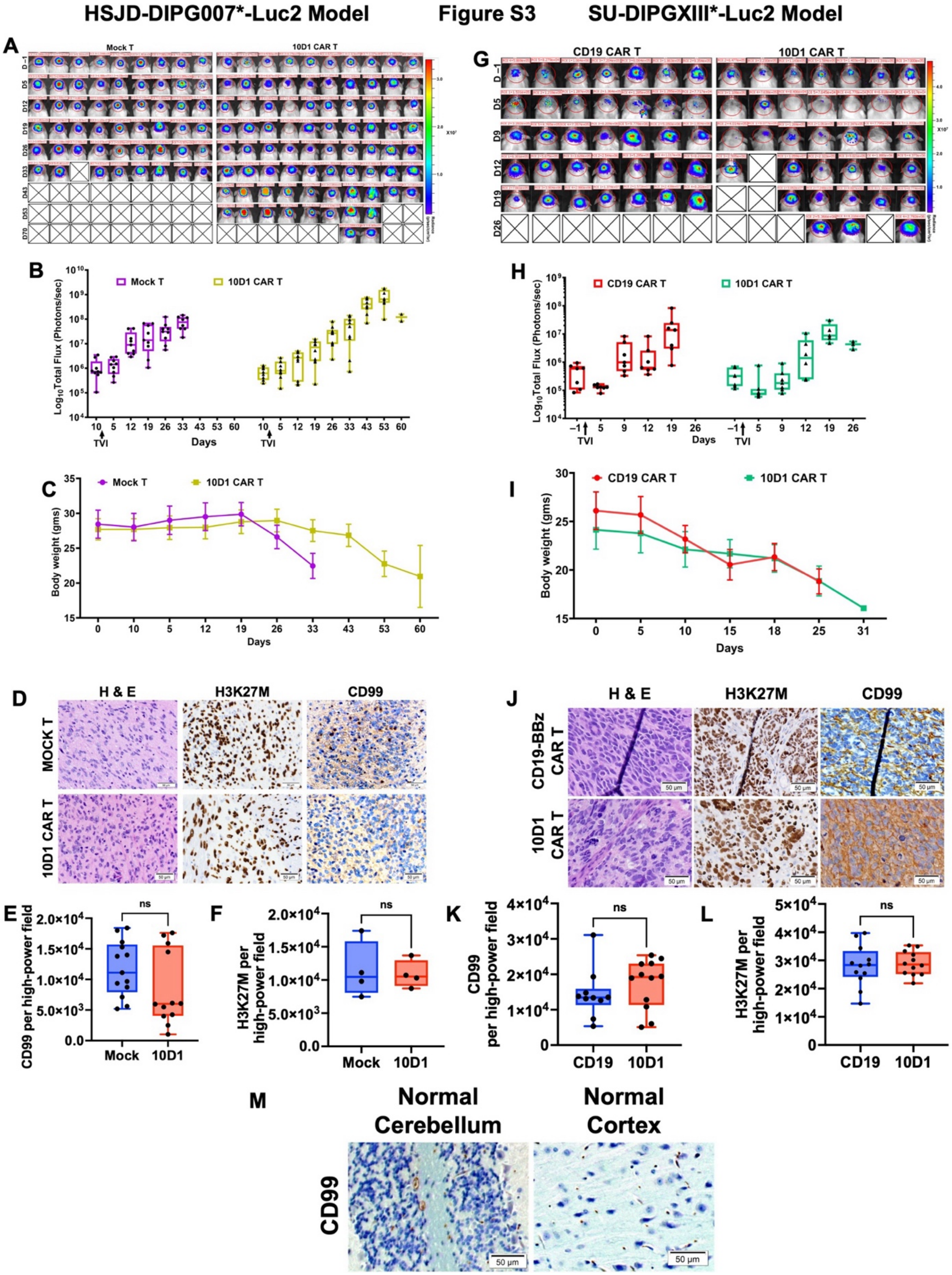

**Figure S3: Antitumor efficacy, histopathological assessment, and tolerability of systemically administered 10D1 CAR T cells in orthotopic pontine DMG xenograft models.** (**A-D**) *Assessing the efficacy of a single dose of 10D1 CAR T delivered via TVI in the HSJD-DIPG007-Luc2 xenograft model.* **(A)** Serial bioluminescence imaging (BLI) of all mice bearing HSJD-DIPG007-Luc2 xenografts treated with mock T cells ($n = 9$) or 10D1 CAR T cells ($n = 10$) at the indicated time points following luciferin administration. Representative images from these treatment groups are shown in Figure 2B. (**B**). Quantification of tumor-associated bioluminescence signals ($\log_{10}$-transformed total flux, photons/s) at the indicated time points before and after TV**I,** shown as box plots**.** (**C**). Changes in mean body weight of mice in the indicated groups over the experimental period (D). Representative immunohistochemical (IHC) staining for H3K27M and CD99 in brain tissues collected at the endpoint from mice in the treatment groups described in (A). Corresponding H&E staining of tumor regions is shown in (D). Quantification of CD99 (E) and H3K27M (F) from at least 10 high-power fields of IHC images shown in (D). (**G-L**) Evaluation of the antitumor efficacy of a single dose of 10D1 CAR T cells administered via TVI in the highly aggressive SU-DIPGXIII*-Luc2 xenograft model. (**G**) Serial BLI of SU-DIPGXIII*-Luc2-bearing mice treated with control CD19 (n=7) or 10D1 (n=7) CAR T cells. (H) Boxplot showing tumor-associated bioluminescence signals ($\log_{10}$-transformed total flux, photons/s) at the indicated time points before and after TVI. (I). Changes in the average body weight of mice in the indicated treatment groups over the experimental period (J). Representative fields of IHC staining for H3K27M and CD99 in brain tissues collected at endpoint from mice treated as described in (G). Corresponding H&E staining of tumor regions is shown. **(K-L)** Quantification of CD99 (K) and H3K27M (L) from at least 10 high-power fields of IHC images shown in (J). Results are presented as boxplots, with medians indicated by lines within the boxes, and the range from minimum to maximum shown by the boxes and dots representing individual values (K-L). (**M**) Representative IHC staining for CD99 in normal mouse cerebellar and cortical tissues that received 10D1 CAR T, collected at the study endpoint. Data are presented as mean ± SEM. Statistical significance was determined by an unpaired Student’s t-test. ns = not significant. Results are presented as boxplots, with medians indicated by lines within the boxes, and the range from minimum to maximum shown by the boxes and dots representing individual values.

### Supplemental Figure S4:

**VUMC-DIPG10-Luc2 Model**

**Figure S4**

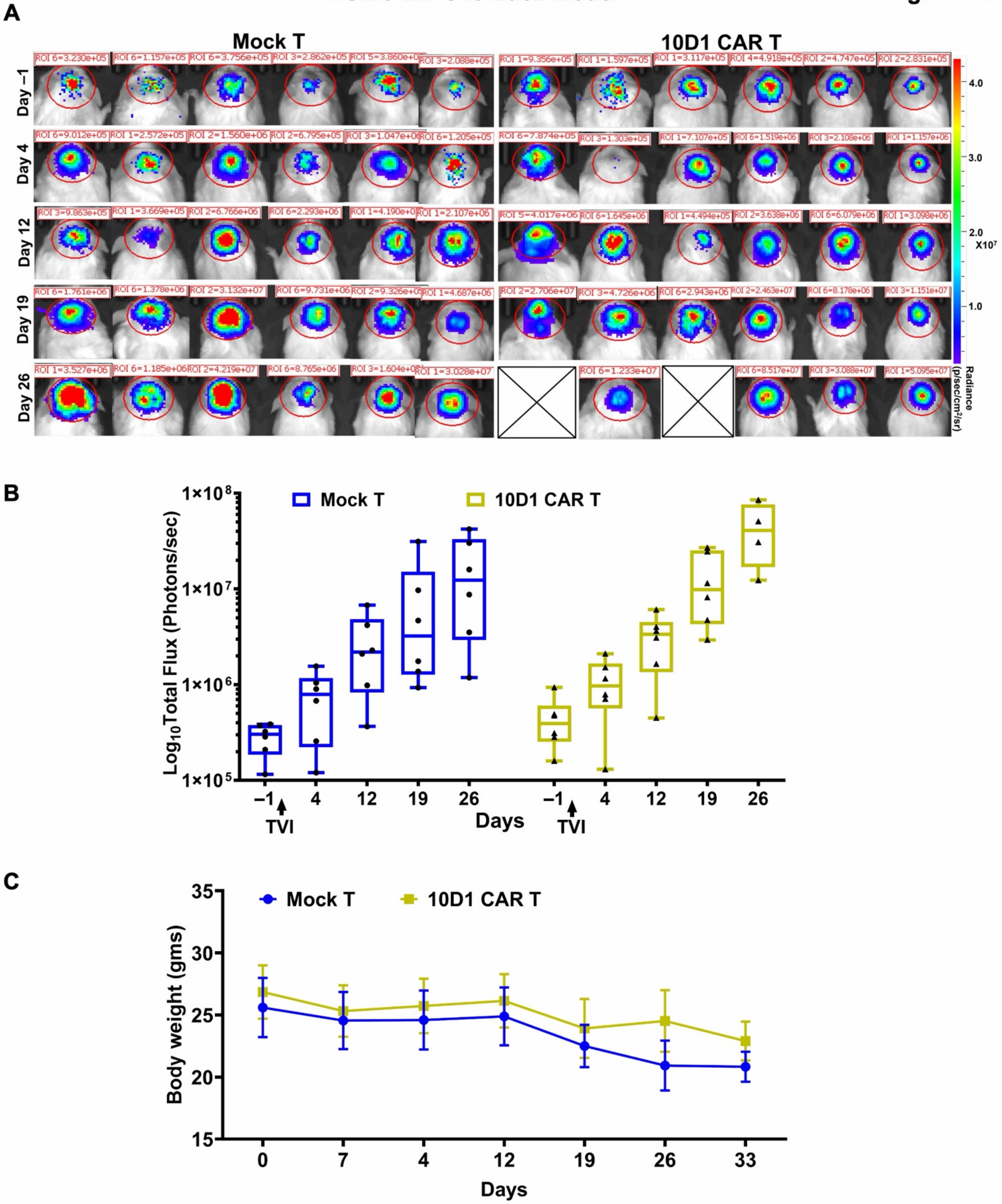

**Figure S4: Antitumor activity and tolerability of systemically administered 10D1 CAR T cells in an orthotopic H3-wildtype pontine high-grade glioma xenograft model. (A)** Complete set of longitudinal bioluminescence imaging (BLI) images of mice bearing VUMC-DIPG10-Luc2 xenografts treated with mock T cells ($n = 6$) or 10D1 CAR T cells ($n = 6$) at the indicated time points following luciferin administration. Representative images are shown in Figure 2H**. (B)** Boxplot showing quantification of bioluminescence signals ($Log_{10}$Total Flux (photons/sec) at the indicated time points for each treatment group before and after TVI. Results are presented as boxplots, with medians indicated by lines within the boxes, and the range from minimum to maximum shown by the boxes and dots representing individual values. **(C)** Changes in mean body weight of mice in the indicated groups over the experimental period. Body weight data are presented as mean ± SEM.

### Supplemental Figure S5:

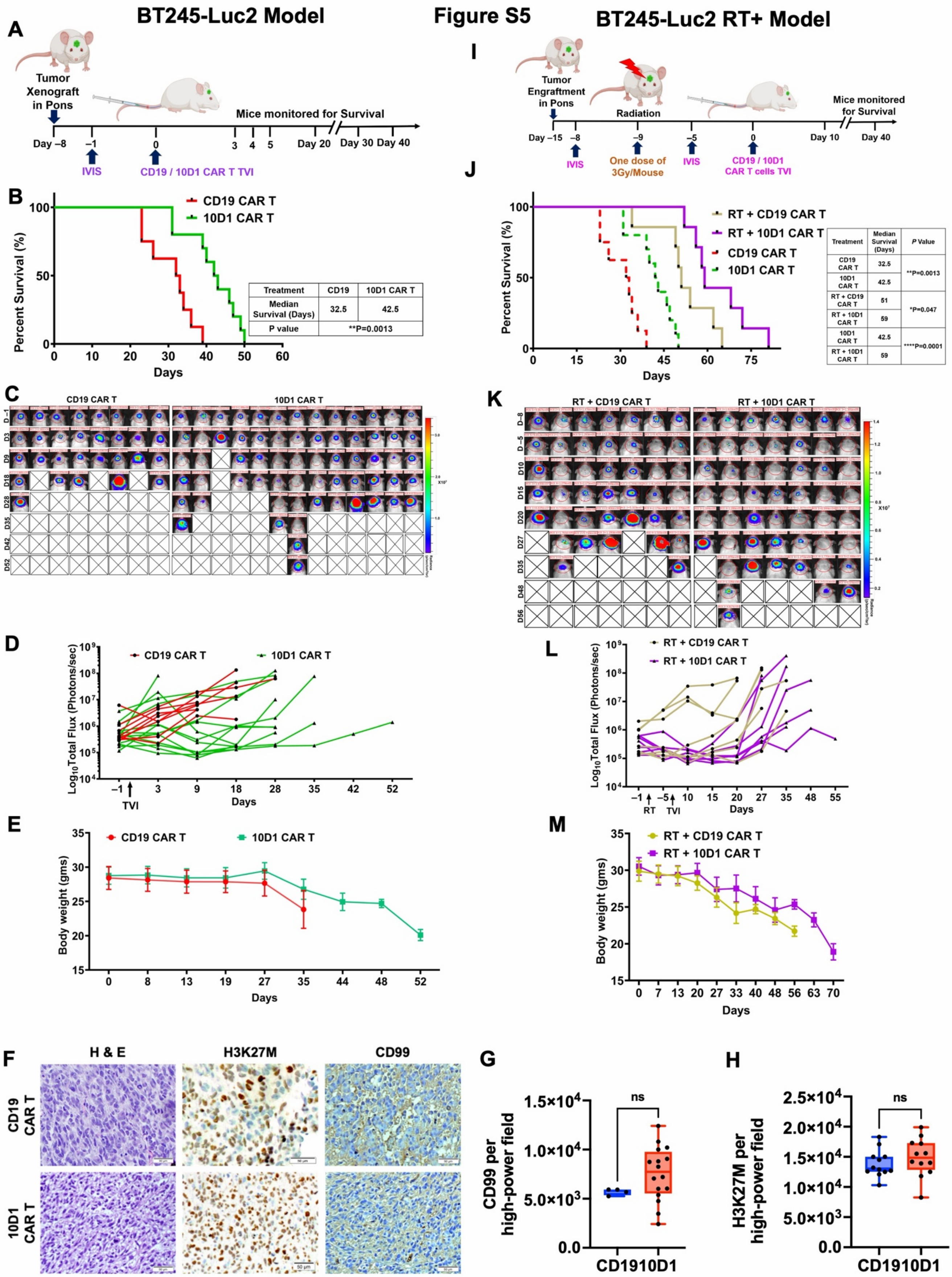



| Treatment | CD19 | 10D1 CAR T |
| --- | --- | --- |
| Median Survival (Days) | 32.5 | 42.5 |
| P value | **P=0.0013 | |

| Treatment | Median Survival (Days) | *P* Value |
| --- | --- | --- |
| CD19 CAR T | 32.5 | **P=0.0013 |
| 10D1 CAR T | 42.5 | |
| RT + CD19 CAR T | 51 | *P=0.047 |
| RT + 10D1 CAR T | 59 | |
| 10D1 CAR T | 42.5 | ****P=0.0001 |
| RT + 10D1 CAR T | 59 | |

**Figure S5: Antitumor efficacy and tolerability of systemically administered 10D1 CAR T cells, alone or combined with radiotherapy, in an orthotopic pontine DMG xenograft model.** *(A–H) Efficacy of a single dose of 10D1 CAR T cells administered by tail vein injection (TVI) in the BT245-Luc2 xenograft model.* **(A)** Schematic of the experimental design for BT245-Luc2 xenograft mice treated with control CD19 or 10D1 CAR T cells. **(B)** Kaplan–Meier survival analysis of mice treated with control CD19 (n = 8) or 10D1 (n = 13) CAR T cells. Median survival times and the corresponding *P* value are indicated ($**P = 0.0013$). **(C)** Complete set of longitudinal BLI images of all mice in both treatment groups at the specified time points. **(D)** Longitudinal quantification of tumor-associated bioluminescence signals in individual mice before and after intravenous administration of control CD19 or 10D1 CAR T cells. **(E)** Change in mean body weight of mice in each treatment group over the experimental period. **(F)** Representative IHC staining for H3K27M and CD99 in brain tissue collected at endpoint from mice in the treatment groups described in (A), with corresponding H&E staining of tumor regions. **(G–H)** Quantification of CD99 (G) and H3K27M (H) from at least 10 high-power fields of the IHC images in (F). *(I–M) Efficacy of a single dose of 10D1 CAR T cells administered by TVI following radiotherapy (RT) in the BT245-Luc2 xenograft model.* **(I)** Schematic of the experimental design: mice bearing BT245-Luc2 tumors received a single 3 Gy dose of RT followed by intravenous administration of CD19 or 10D1 CAR T cells. **(J)** Kaplan–Meier survival analysis of mice treated with RT followed by control CD19 (n = 7) or 10D1 (n = 7) CAR T cells. Median survival times and the corresponding *P* values are indicated. Survival curves from (B) are overlaid as dotted lines for comparison. **(K)** Complete set of longitudinal BLI images of all mice in each treatment group at the specified time points. **(L)** Quantification of BLI signals from individual mice before and after intravenous administration of CD19 or 10D1 CAR T cells. **(M)** Change in mean body weight of mice in each treatment group over the experimental period. Data are presented as mean ± SEM unless otherwise stated. Statistical significance was determined using the log-rank (Mantel–Cox) test for survival analyses and an unpaired Student’s *t*-test for other comparisons, as appropriate. ns, not significant.

### Supplemental Figure S6:

#### Figure S6

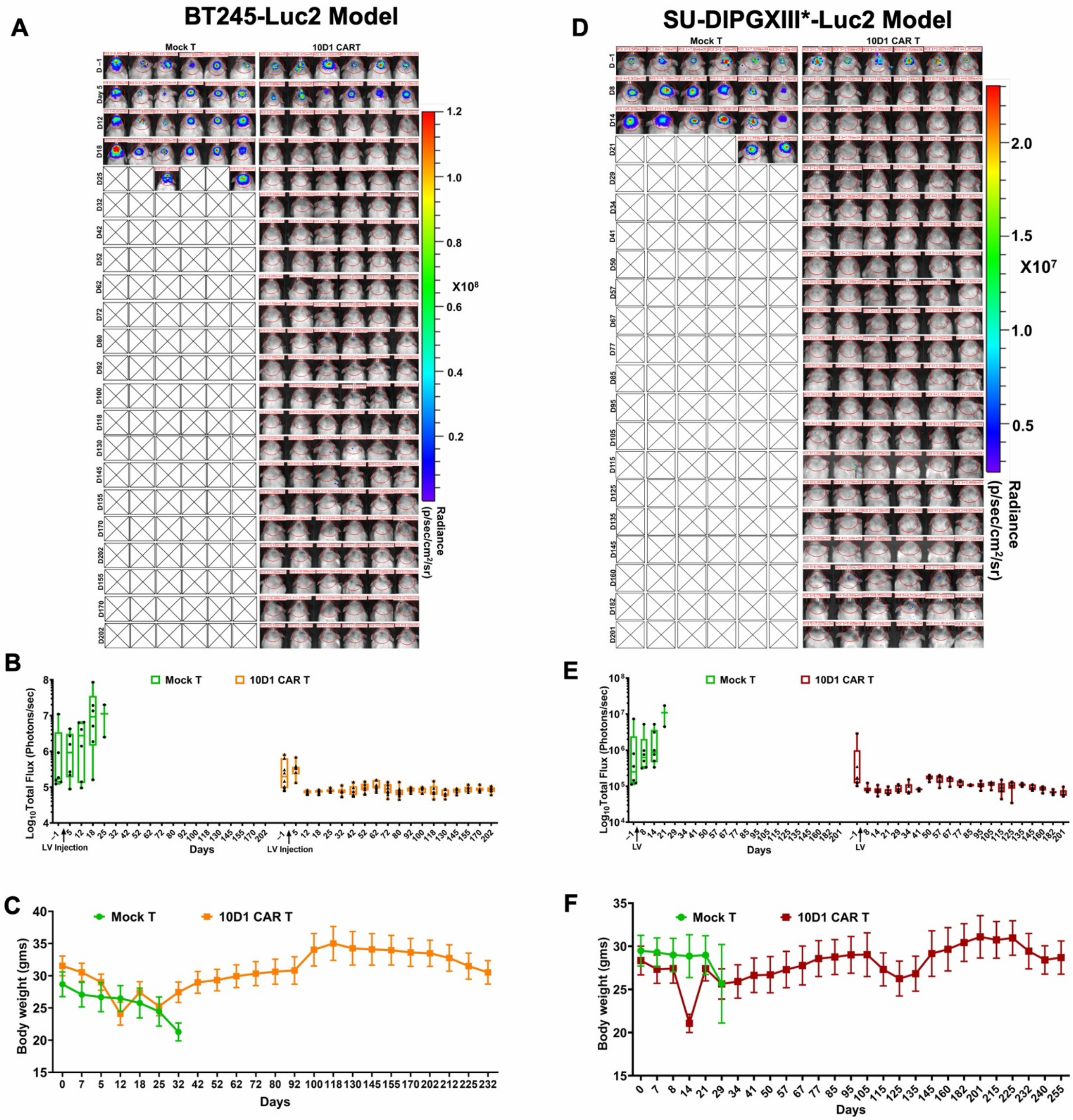

**Figure S6: Antitumor efficacy and tolerability of locoregionally administered 10D1 CAR T cells in orthotopic pontine DMG xenograft models.** *(**A-C**) Evaluation of the efficacy of a single dose of 10D1 CAR T administered into the intracerebroventricular (ICV) space in the lateral ventricle (LV) in the BT245-Luc2 xenograft model.* BLI of tumor signals in each mouse used in each treatment group on the indicated days in the BT245-Luc2 xenograft model treated with mock control (n=6 mice) or 10D1 (n=6 mice) CAR T cells (**A)**. Boxplot showing $Log_{10}$Total Flux (photons/sec) BLI intensities of the tumor from the indicated days for each group before and after ICV administration of CAR T cells. (**B**). Changes in average body weight of mice across the two treatment groups during the experimental period (**C)**. *(**D-F**) Evaluation of the efficacy of a single dose of 10D1 CAR T delivered into the ICV space in the highly aggressive SU-DIPGXIII*-Luc2 xenograft model.* BLI expression of the mouse brain in each treatment group on the indicated days for the SU-DIPGXIII*-Luc2 xenograft model treated with control mock T (n=6 mice) and 10D1 (n=6 mice) CAR T cells via the LV space (**D**). Boxplot showing $Log_{10}$Total Flux (photons/sec) BLI intensities of the tumor at various days for each group, before and after LV administration of CAR T cells. Results are displayed as boxplots, with medians (lines inside boxes), the range from minimum to maximum (boxes), and individual data points represented by dots (**E**). Changes in the average body weight in the mice from the two treatment groups (**F**). Results are shown as boxplots, with medians (lines in boxes), the range from minimum to maximum (boxes), and individual data points (dots) (**C** and **F**). Data are presented as mean ± SEM (**B** and **E**).

### Supplemental Figure S7:

#### Figure S7

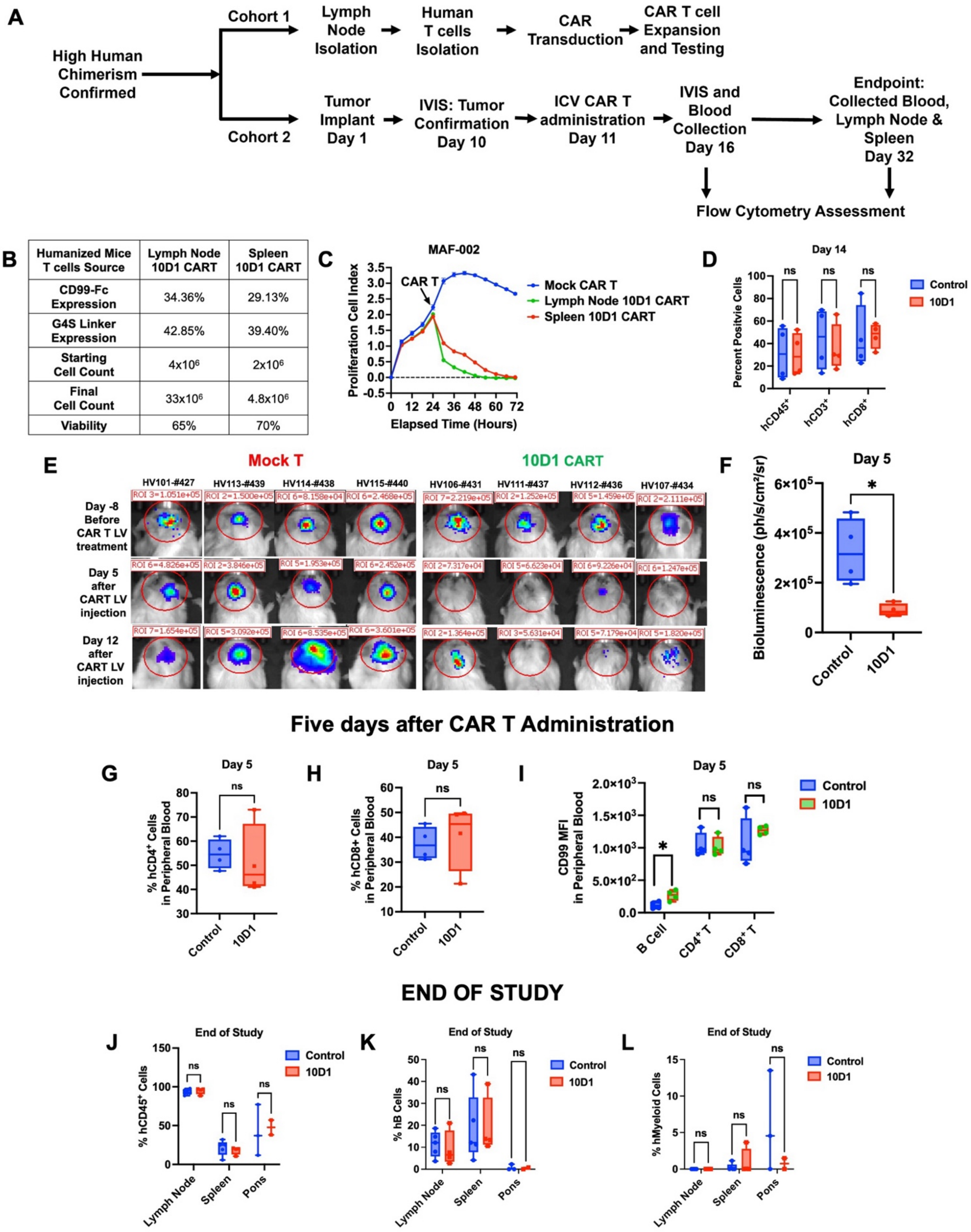


B

| Humanized Mice T cells Source | Lymph Node 10D1 CART | Spleen 10D1 CART |
| --- | --- | --- |
| CD99-Fc Expression | 34.36% | 29.13% |
| G4S Linker Expression | 42.85% | 39.40% |
| Starting Cell Count | $4x10^6$ | $2x10^6$ |
| Final Cell Count | $33x10^6$ | $4.8x10^6$ |
| Viability | 65% | 70% |

**Figure S7: Generation and functional characterization of 10D1 CAR T cells derived from humanized mice and evaluation of antitumor efficacy and potential on-target/off-tumor toxicity following locoregional administration. (A)** Schematic representation of the experimental design illustrating CAR T-cell generation from human T cells isolated from the humanized mice following confirmation of human chimerism, orthotopic implantation of BT245-Luc2-GFP cells into the pons of humanized mice, and subsequent flow cytometric assessment of CAR T-cell persistence and potential toxicity. (**B**) Table summarizing the characteristics of 10D1 CAR T cells generated from lymph node- and spleen-derived T cells of humanized mice. (**C**) xCELLigence assay measuring patient-derived K27M-MT MAF-002 cell lysis over time following treatment with 10D1 CAR T cells generated from lymph node- and spleen-derived T cells of humanized mice or mock T. Data are presented as mean ± SEM. (**D**) Flow cytometric assessment of human chimerism in peripheral blood on day 14, prior to tumor implantation, showing the frequencies of human $CD45^+$, $CD3^+$, and $CD8^+$ cells. (**E**) longitudinal BLI images of mice bearing BT245-Luc2 xenografts treated with mock control ($n = 4$ mice) or lymph node-derived 10D1 CAR T cells ($n = 4$ mice) on the indicated days. (**F**) Quantification of tumor-associated bioluminescence intensities, expressed as $\log_{10}$total flux (photons/s), for each treatment group on day 5 following ICV administration of CAR T cells. **(G–I)** Flow cytometric analysis of peripheral blood on day 5, showing the frequencies of circulating human $CD4^+$ (**G**) and $CD8^+$ (**H**) T cells, as well as CD99-expressing human T- and B-cell populations (**I**). **(J–L)** Flow cytometric analysis of single-cell suspensions isolated from the lymph nodes, spleen, and pons, showing the frequencies of human $CD45^+$ T (**J**), human B- (**K**), and human myeloid (**L**) cells. Results are shown as boxplots, with medians (lines in boxes), the range from minimum to maximum (boxes), and individual data points (dots) (**F-L**). Statistical significance was determined by an unpaired Student’s t-test. ns = not significant, *$P < 0.05$.

### Supplemental Figure S8:

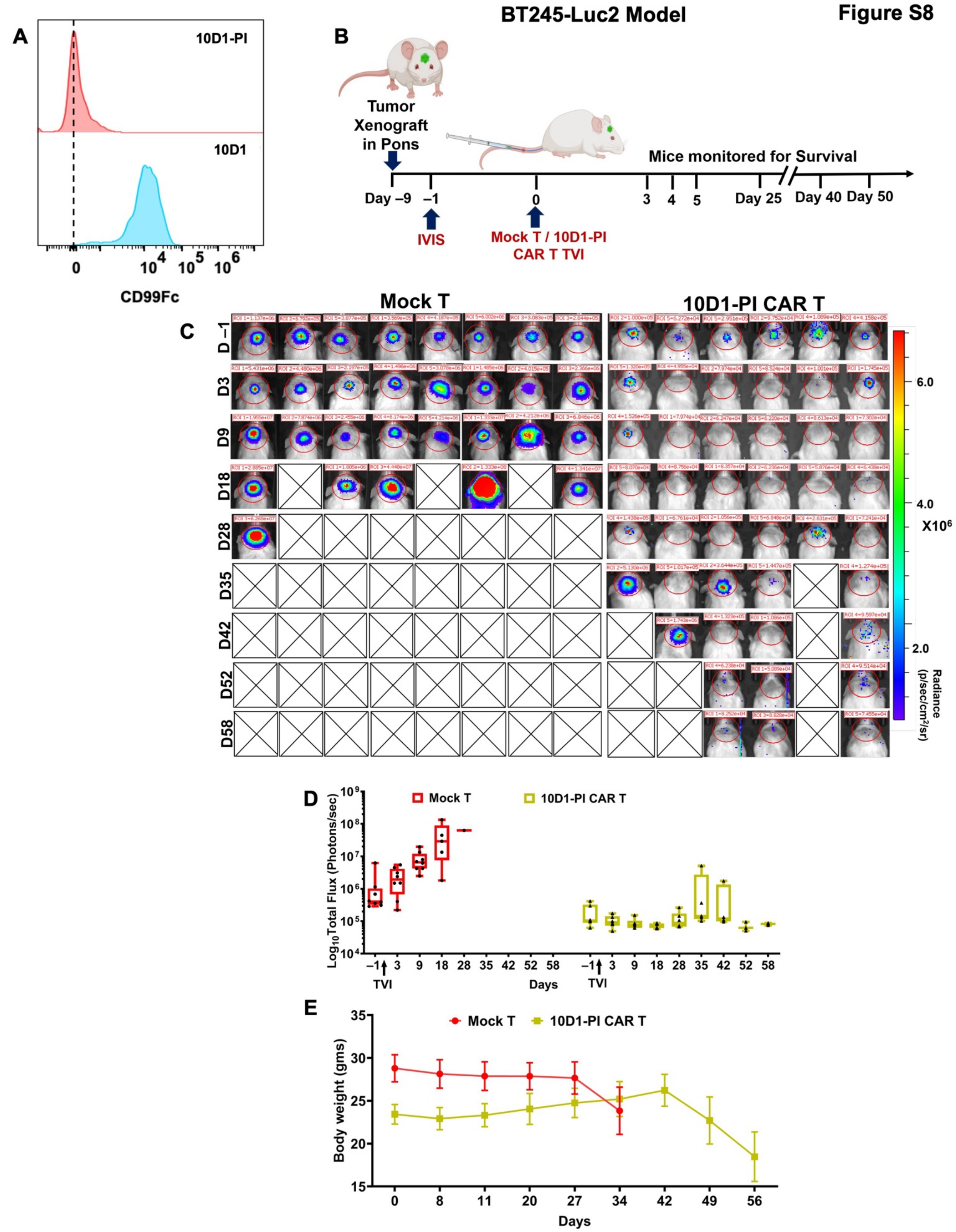

**Figure S8: Antitumor efficacy and tolerability of pharmacologically pretreated 10D1 CAR T cells following systemic administration in an orthotopic pontine DMG xenograft model.** **(A)** Flow cytometric analysis of cell surface expression in pharmacologically pretreated (10D1-PI) and untreated 10D1 CAR T cells using CD99-Fc antibody binding. **(B)** Schematic overview of the experimental design for mice bearing BT245-Luc2 xenografts treated with mock T control or 10D1-PI CAR T cells via tail vein injection. **(C)** Longitudinal BLI images of individual mice in the indicated treatment groups at the specified time points. **(D)** Quantification of tumor-associated bioluminescence intensities, expressed as total flux (photons/s), before and after CAR T-cell administration via TVI. Data are presented as box plots showing medians, minimum-to-maximum ranges, and individual data points. **(E**) Changes in mean body weight of mice in the indicated treatment groups over experimental time. A marked reduction in body weight associated with tumor progression was observed in mock-treated mice. Body weight data are presented as mean ± SEM.

### Supplemental Figure S9:

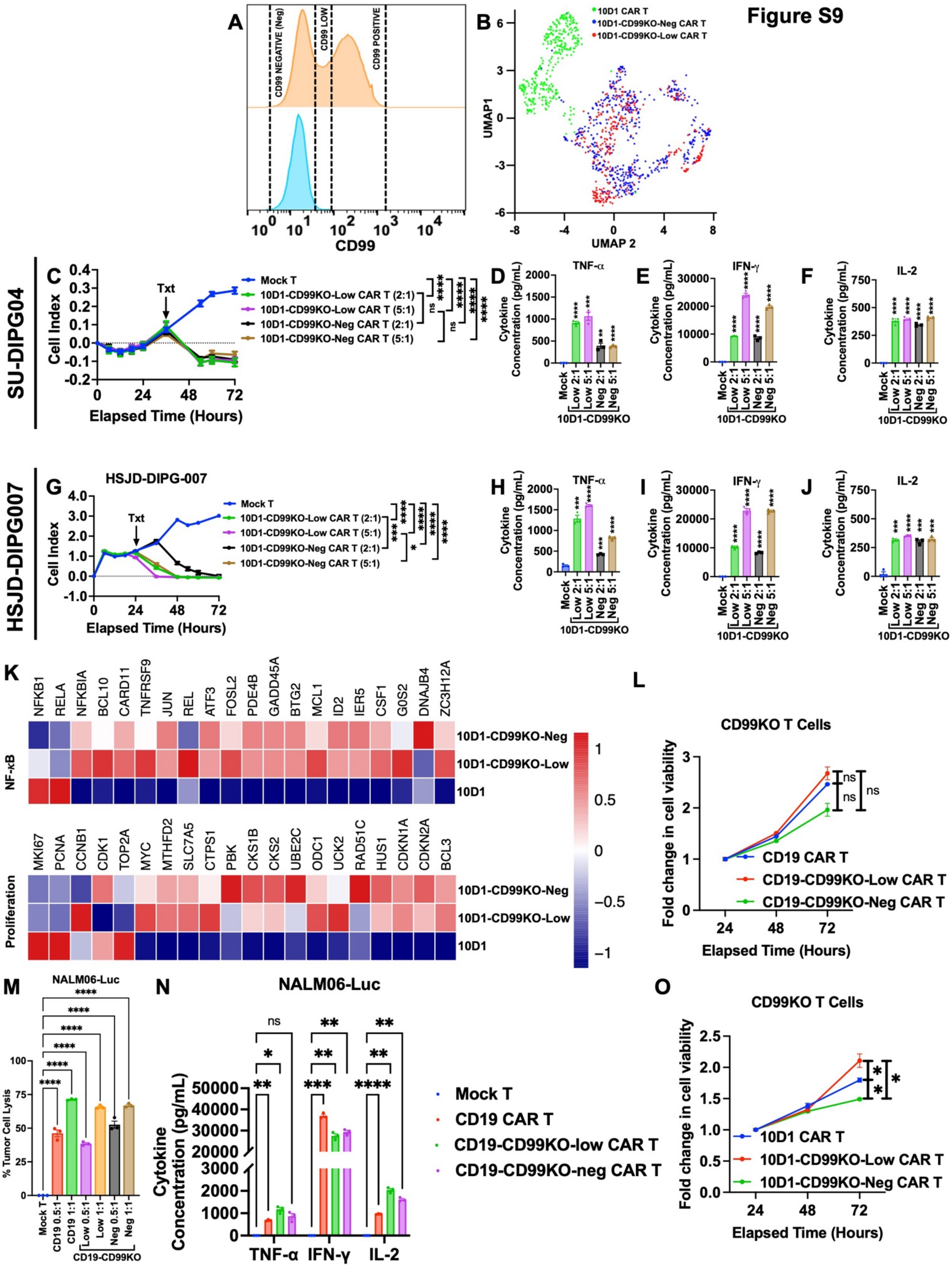

**Figure S9: Functional and transcriptional characterization of fratricide-resistant 10D1 CAR T cells following CRISPR/Cas9-mediated CD99 editing**(**A**) Flow cytometric gating strategy for sorting CRISPR/Cas9-edited 10D1 CAR T cells into CD99-negative (neg) and CD99-low populationsthe CD99-positive population was excluded from collection. **(B**) Uniform Manifold Approximation and Projection (UMAP) plots depicting single-cell CD99 transcript expression in $G4S^+$ 10D1 CAR T cells, including the CD99-negative (10D1-CD99KO-Neg) and CD99-low (10D1-CD99KO-Low) populations . (**C**) Real-time xCELLigence cytotoxicity assay assessing K27M-MT SU-DIPG04 tumor cell lysis over time following treatment with mock T cells, 10D1-CD99KO-Neg CAR T cells, or 10D1-CD99KO-Low CAR T cells at the indicated E:T ratios. (**D-F**) Quantification of TNF-αα **(D)**, IFN-γγ **(E)**, and IL-2 **(F)** following co-culture with SU-DIPG04 tumor cells at the indicated E:T ratios. **(G**) Real-time xCELLigence cytotoxicity assay assessing K27M-MT HSJD-DIPG-007 tumor cell lysis over time following treatment with mock T cells, 10D1-CD99KO-Neg CAR T cells, or 10D1-CD99KO-Low CAR T cells at the indicated E:T ratios. (**H-J**) Quantification of TNF-α **(H)**, IFN-γ **(I)**, and IL-2 **(J)** secretion following co-culture with HSJD-DIPG007 cells at the indicated E:T ratios. (**K**) Heatmaps depicting enrichment of NF-κB-related and proliferation-associated transcriptional programs in unedited 10D1, 10D1-CD99KO-Neg, and 10D1-CD99KO-Low CAR T cells. (**L**) Longitudinal assessment of fold changes in the viability of CD19, CD19-CD99KO-Low, and CD19-CD99KO-Neg CAR T cells over 72 h. (**M**) Luciferase-based cytotoxicity assay quantifying the percentage of NALM06-Luc tumor cell lysis following co-culture with CD99-unedited and CD99-edited CD19 CAR T cells at the indicated E:T ratios. (**N**) Quantification of TNF-α, IFN-γ, and IL-2 secretion following co-culture of unedited and CD99-edited CD19 CAR T cells with NALM06-Luc cells at an E:T ratio of 1:1. (O) Assessment of fold changes in the viability of 10D1, 10D1-CD99KO-Low, and 10D1-CD99KO-Neg CAR T cells over72 h. Data are presented as mean ± SEM. Cytokine and luciferase-based cytotoxicity assays were performed with three ($n = 3$) replicates and xCELLigence assays with four ($n = 4$) replicates. Statistical significance was determined using an unpaired Student’s *t*-test, one-way ANOVA followed by Tukey’s multiple-comparisons test, or two-way ANOVA with the Geisser–Greenhouse correction, as appropriate. ns = not significant, *$P < 0.05$; **$P < 0.01$; ***$P < 0.001$; ****$P < 0.0001$.

### Supplemental Figure S10:

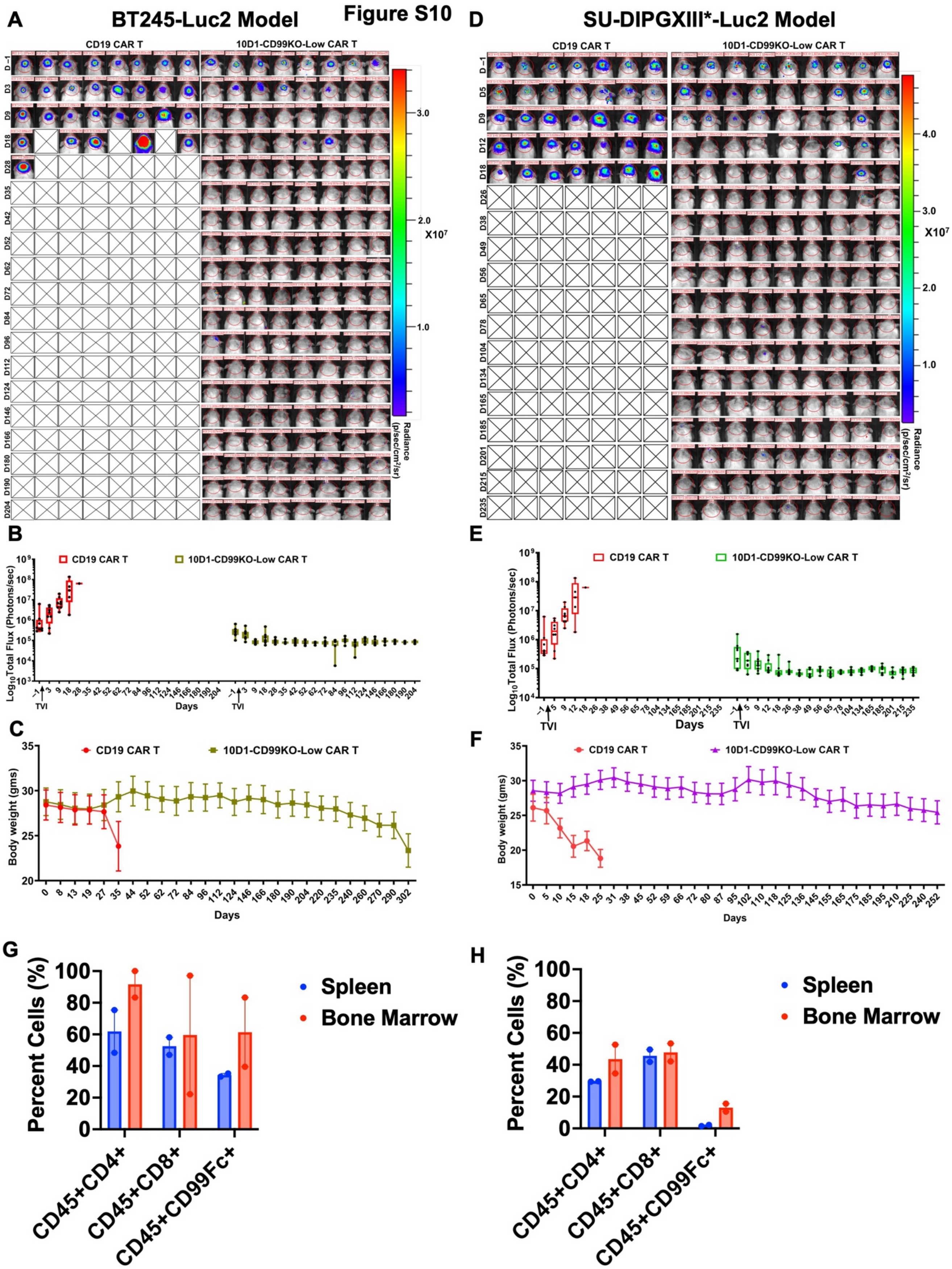

**Figure S10: Antitumor efficacy, tolerability, and persistence of systemically administered CRISPR/Cas9-edited 10D1-CD99KO-Low CAR T cells in orthotopic pontine DMG xenograft models.** *(A-C) Evaluation of the anti-tumor effect of a single dose of 10D1-CD99KO-Low CAR T administered via TVI in the BT245-Luc2 pons xenograft model.* (**A**) Longitudinal BLI images of all mice in the CD19 CAR T-treated group (n = 8 mice) and the 10D1-CD99KO-Low CAR T-treated group (n = 8 mice) on the specified days. (**B**) Quantification of tumor-associated $BLILog_{10}$Total Flux (photons/sec) at the indicated time points for each group before and after TVI. (**C**) Change in average body weight in the mice from the two treatment groups showed a significant loss in the control-treated mice due to tumor burden, while the mice treated with 10D1-CD99KO-Low CAR T experienced increased and stable weight throughout the entire experimental period. *(D-F) Evaluation of the efficacy of a single dose of 10D1-CD99KO-Low CAR T cells delivered via TVI in the highly aggressive SU-DIPGXIII*-Luc2 pons xenograft model.* (**D)** BLI of mice in the CD19 CAR T-treated group (n = 7 mice) and the 10D1-CD99KO-Low CAR T-treated group (n = 9 mice) on the specified days. (**E**) Total Flux (photons/sec) tumor BLI values for each group before and after TVI, shown as boxplots. (**F**) Changes in the average body weight of mice across the two treatment groups indicate that control-treated mice experienced a significant decrease due to tumor burden. In contrast, mice treated with 10D1-CD99KO-Low CAR T cells gained weight and showed no signs of tumor for the longest experimental period. (**G-H**) Flow cytometric analysis of the persistence of human $CD4^+$, $CD8^+$, and CD99-$Fc^+$ cells in the spleen and bone marrow of mice bearing orthotopic BT245-Luc2 (**G**) or SU-DIPGXIII*-Luc2 (**H**) pontine xenografts following treatment with 10D1-CD99KO-Low CAR T cells. $CD4^+$, $CD8^+$, and CD99-$Fc^+$ cell populations were gated within the human $CD45^+$ population ($n$ = 2 organs). Data are presented as box plots showing medians (horizontal lines within boxes), minimum-to-maximum ranges (boxes), and individual data points (dots) (**B** and **E**). Data in panels **C**, **F**, G, and **H** are presented as mean ± SEM.

### Supplemental Figure S11:

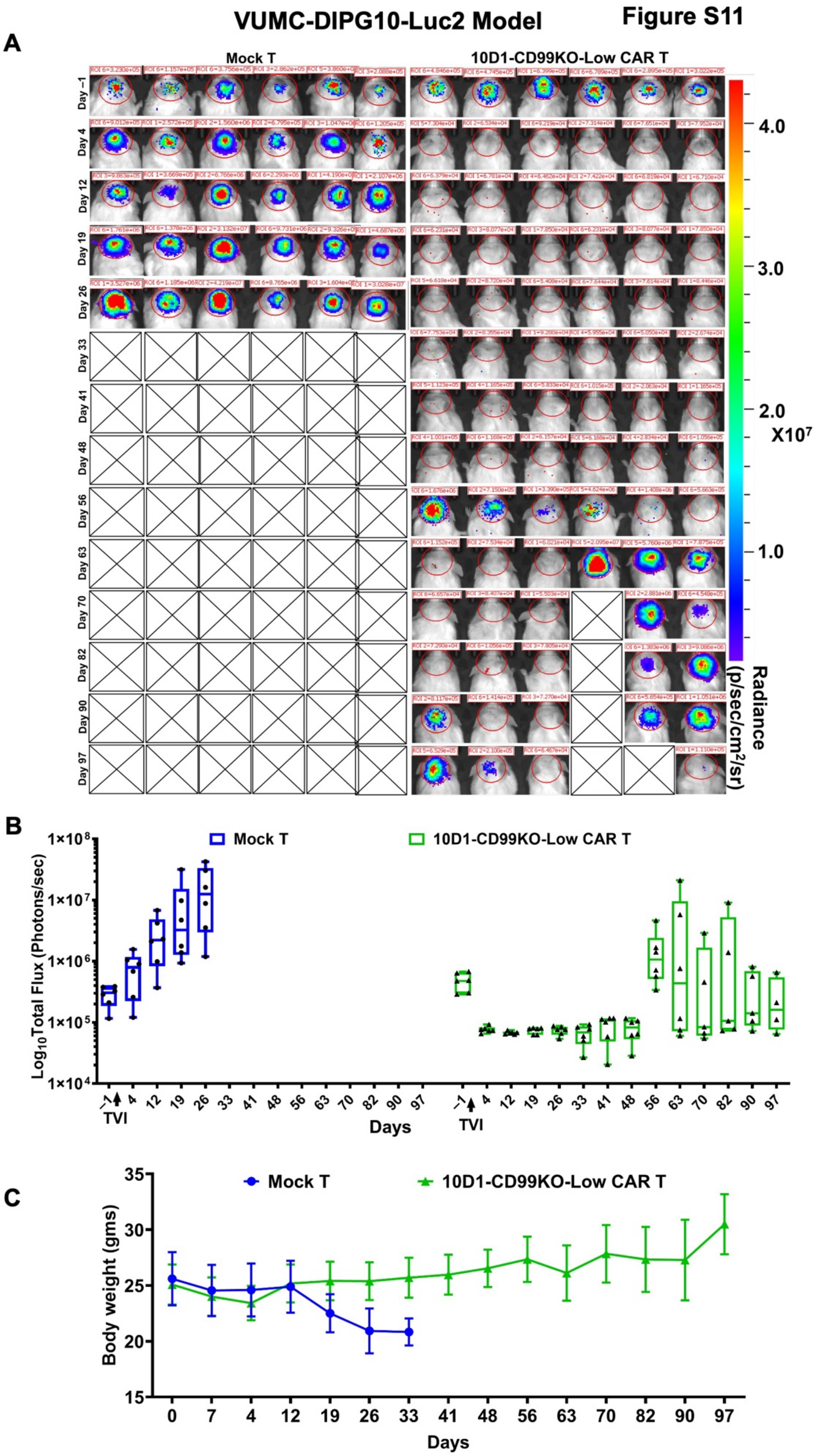

**Figure S11: Efficacy of CRISPR/Cas9-mediated CD99-edited 10D1 CAR T cells (10D1-CD99KO-Low) against H3-WT pHGG VUMC-DIPG10-Luc2 pontine xenografts following single-dose administration via tail vein injection (TVI). (A)** BLI of intracranial tumors in individual mice from each treatment group on the indicated days. **(B)** Quantification of tumor bioluminescence intensities at the indicated time points before and after intravenous administration of mock T (n = 6 mice) cells or 10D1-CD99KO-Low CAR T (n = 6 mice) cells. Data are presented as box plots showing medians (horizontal lines within boxes), minimum-to-maximum ranges (boxes), and individual data points (dots). **(C)** Changes in body weight over time for both treatment groups throughout the study. Body weight data are presented as mean ± SEM. *Note: The mock T cell control group is shared with Supplementary Figure S4A, as these experiments were conducted concurrently.*

### Supplemental Figure S12:

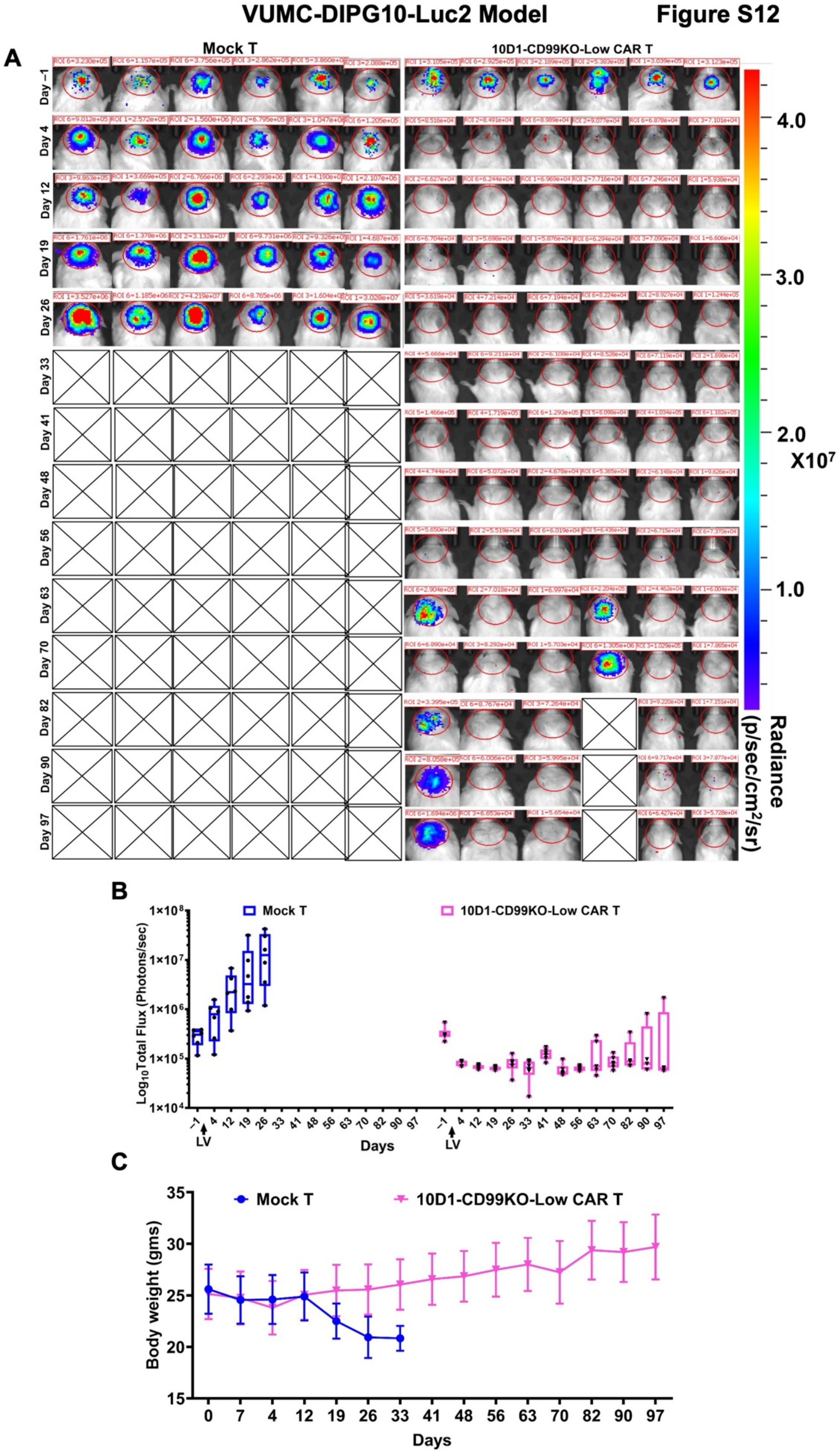

**Figure S12: Antitumor efficacy and tolerability of locoregionally administered CRISPR/Cas9-edited 10D1-CD99KO-Low CAR T cells in an orthotopic H3-wildtype pontine high-grade glioma xenograft model. (A)** BLI of intracranial tumors in individual mice from the mock CAR T group (n=6 mice) and the 10D1-CD99KO-Low CAR T group (n=6 mice) on the indicated days. **(B)** Quantification of tumor bioluminescence intensities at the indicated time points before and after ICV administration of mock T cells or 10D1-CD99KO-Low CAR T cells. Data are presented as box plots showing medians (horizontal lines within boxes), minimum-to-maximum ranges (boxes), and individual data points (dots). **(C)** Changes in mean body weight over time for both treatment groups throughout the study. Body weight data are presented as mean ± SEM. *Note: The mock T cell control group is shared with Supplementary Figure S4A, as these experiments were conducted concurrently.*

### Supplemental Figure S13:

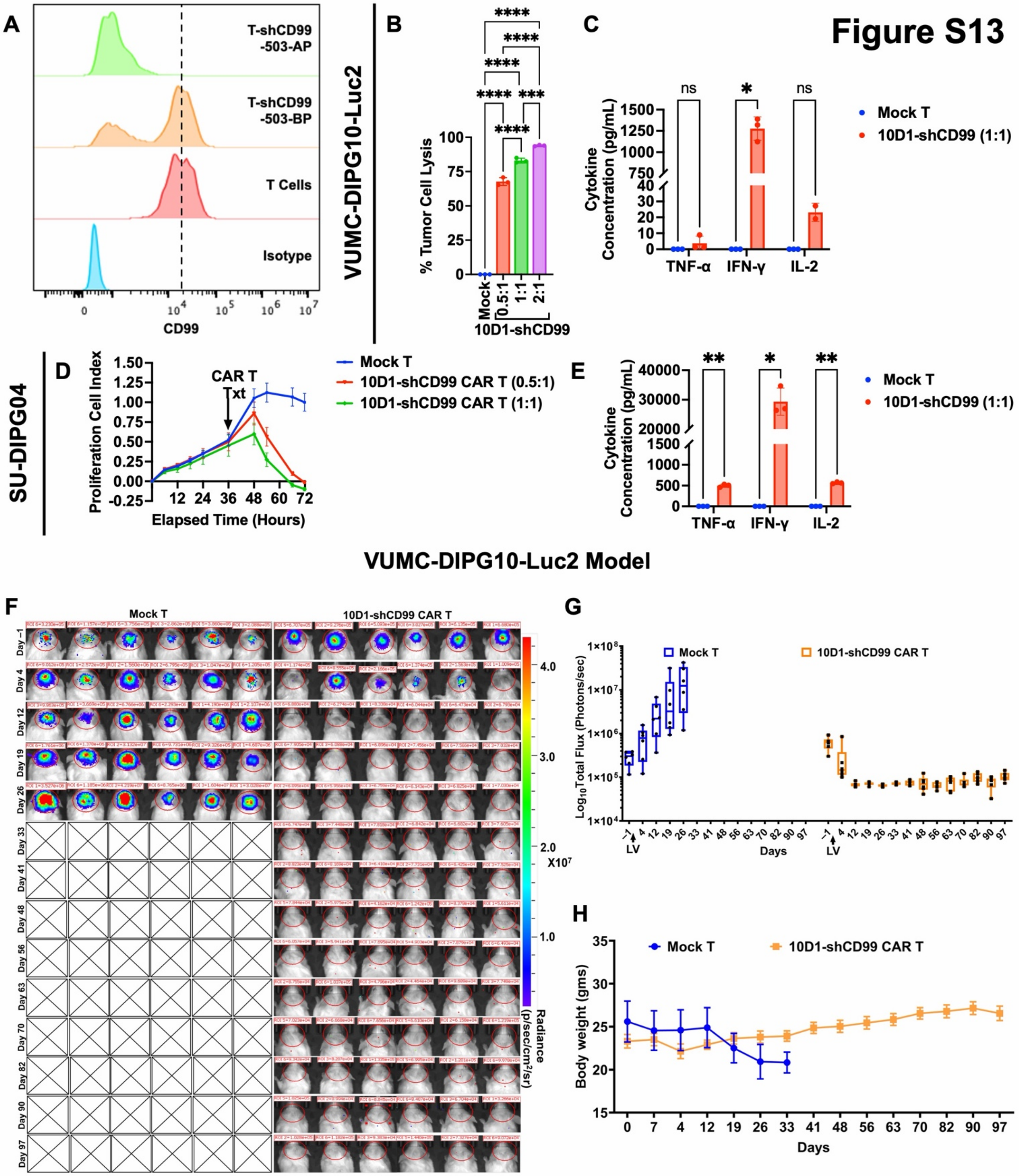

**Figure S13: Independent validation of CD99 downregulation as a strategy to enhance 10D1 CAR T-cell function and antitumor efficacy using shRNA-mediated CD99 knockdown. (A**) Flow cytometric analysis of cell surface CD99 expression in 10D1-shCD99 CAR T cells before and after puromycin-mediated selection of shCD99-transduced cells, compared with unmodified 10D1 CAR T cells. **(B**) *In vitro* luciferase-based cytotoxicity assay assessing VUMC-DIPG10-Luc2 tumor cell lysis following 24 hours of co-culture with 10D1-shCD99 CAR T cells or mock T cells at the indicated E:T ratios. **(C)** Quantification of cytokine secretion following co-culture of 10D1-shCD99 CAR T cells with VUMC-DIPG10-Luc2 tumor cells at an E:T ratio of 1:1. (**D**) Real-time xCELLigence assay demonstrating reduced SU-DIPG04 tumor cell proliferation following co-culture with 10D1-shCD99 CAR T cells at the indicated E:T ratios. (**E**) Quantification of cytokine secretion following co-culture of 10D1-shCD99 CAR T cells with SU-DIPG04 tumor cells at an E:T ratio of 1:1. **(F–H)** Evaluation of the antitumor efficacy and tolerability of a single dose of 10D1-shCD99 CAR T cells administered intracerebroventricularly (ICV) in the orthotopic VUMC-DIPG10-Luc2 xenograft model. (**F)** Representative bioluminescence imaging of intracranial tumor burden in mice treated with mock T cells ($n = 6$ mice) or 10D1-shCD99 CAR T cells ($n = 6$ mice) on the indicated days. (**G**) Quantification of tumor bioluminescence intensities at the indicated time points before and after the ICV administration of mock T cells or 10D1-shCD99 CAR T cells. Data are presented as box plots showing medians (horizontal lines within boxes), minimum-to-maximum ranges (boxes), and individual data points (dots). (**H**) Changes in body weight over time in mice treated with mock T cells or 10D1-shCD99 CAR T cells throughout the study. Data are presented as mean ± SEM in panels **B-E** and **H**. Statistical significance was determined using a one-way ANOVA followed by Tukey’s multiple-comparisons test, or two-way ANOVA with the Geisser–Greenhouse correction, as appropriate. Sample sizes were $n = 3$ for cytokine and luciferase assays and $n = 4$ for xCELLigence assays. ns = not significant, $*P < 0.05$; $**P < 0.01$; $***P < 0.001$; $****P < 0.0001$. *Note: The mock control group is shared with Supplementary Figure S4A, as these experiments were conducted concurrently.*

### Supplemental Figure S14:

**Figure S14**

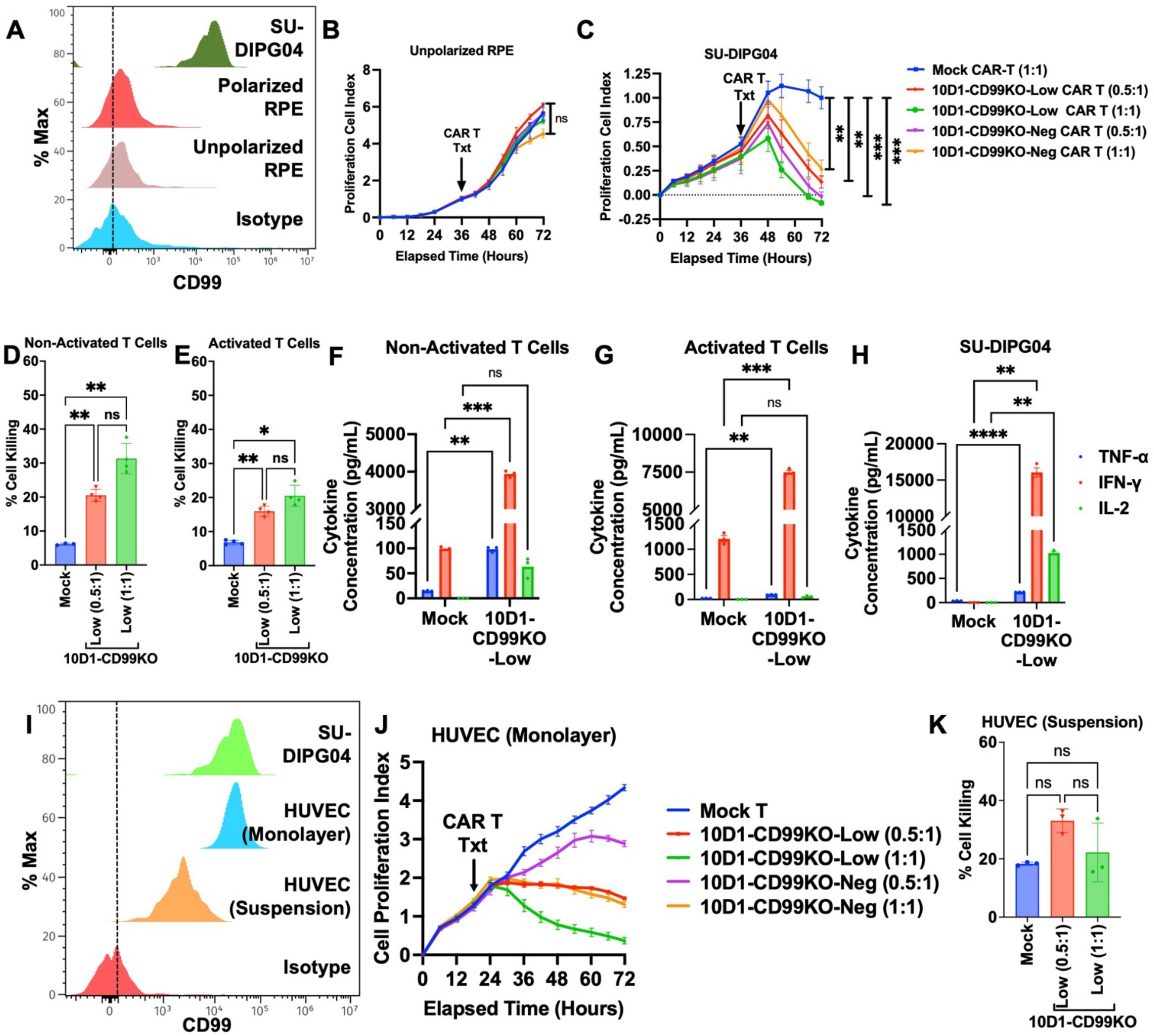

**Figure S14: Evaluation of potential on-target, off-tumor activity of CD99-edited, 10D1CAR T cells against selected normal human cell populations.** (**A**) Flow cytometric analysis of cell surface CD99 expression in hiPSC-RPE cells under polarized and unpolarized conditions, with H3 K27M-mutant SU-DIPG04 tumor cells serving as a tumor reference for CD99 expression. (**B**) Real-time xCELLigence assay assessing the proliferation of unpolarized hiPSC-RPE cells following co-culture with 10D1-CD99KO-Low or 10D1-CD99KO-Neg CAR T cells at the indicated E:T ratios. (**C**) Parallel xCELLigence analysis of K27M-MT SU-DIPG04 tumor cells under the same treatment conditions, performed simultaneously on the same assay plate as the hiPSC-RPE cells in (B) for direct comparison of CAR T-cell activity. **(D–E)** *In vitro* luciferase-based cytotoxicity assays assessing the lysis of non-activated (**D**) and activated (**E**) normal donor T cells following 24 hours of co-culture with mock T cells or 10D1-CD99KO-Low CAR T cells at the indicated E: T ratios. **(F–H)** Quantification of cytokine secretion following co-culture of 10D1-CD99KO-Low CAR T cells with non-activated normal donor T cells (**F**), activated normal donor T cells (**G**), or SU-DIPG04 tumor cells (H) as a reference for tumor-directed CAR T-cell activity,(**H**) at an E:T ratio of 1:1. (**I**) Flow cytometric analysis of cell surface CD99 expression in HUVECs under adherent (monolayer) and suspension culture conditions with SU-DIPG04 tumor cells serving as a reference. (**J**) Real-time xCELLigence assay of HUVECs following co-culture with 10D1-CD99KO-Low or 10D1-CD99KO-Neg CAR T cells at the indicated E:T ratios. (**K**) *In vitro* luciferase-based cytotoxicity assays assessing the lysis of HUVECs following 24 hours of co-culture with mock T cells or 10D1-CD99KO-Low CAR T cells at the indicated E:T ratios. Data are presented as mean ± SEM. Statistical significance was determined using a one-way ANOVA followed by Tukey’s multiple-comparisons test. Sample sizes were $n = 3$ for cytokine and luciferase assays and $n = 4$ for xCELLigence assays. ns = not significant, $*P < 0.05$; $**P < 0.01$; $***P < 0.001$; $****P < 0.0001$.
